# Inferring robust gene expression variation in eukaryotic metatranscriptomes

**DOI:** 10.64898/2026.12.11.773202

**Authors:** Adrià Auladell, Eric Maréchal, Amy D. Willis, Sarah Teichman, Jürgen F. H. Strassert, Frederick A. Matsen, Lucas Czech, Daniel J. Richter

## Abstract

Metatranscriptomes, sequences of the expressed genes of a community, have great potential to profile the responses of microbial eukaryotes to their environment. However, converting metatranscriptomic sequencing reads into reliable estimates of expression variation remains challenging. Three main challenges stand out. First, changes in species abundance are conflated with changes in gene expression regulation. Second, community sequencing data is compositional and, furthermore, may not accurately reflect the community due to sample preparation and sequencing biases. Third, genes evolve at different rates, meaning that sequences from conserved genes may crossmap to closely-related taxa, whereas sequence homology to distantly-related genes may be difficult to identify. These three problems are compounded by the fact that the majority of protist species remain unsequenced, leading to gaps in reference databases used for sequence mapping. Here we propose a framework to quantify and resolve these problems for two common types of analyses: taxon-centric analysis, which identifies differentially expressed genes across the transcriptome of a species of interest, and a gene-centric analysis, which identifies changes in expression of a gene of interest across the sampled eukaryotic community. For the taxon-centric analysis, we quantify crossmapping of conserved gene sequences in the target species versus sister species and outgroups to determine the taxonomic resolution of each gene. We also suggest detection thresholds for when a species is sufficiently abundant in a sample to distinguish signal from noise. For the gene-centric analysis, we place assembled sequences on curated reference phylogenies and apply placement factorization to identify subtrees with significant variation in gene expression in response to environmental gradients. For both analyses, we adopt techniques designed for compositional data, and we adjust for changes in species abundance using two alternative proxies: the expression of a set of housekeeping genes, or abundance estimated from metagenomic data from the same set of samples. We integrate these analyses into a reproducible workflow accompanied by practical recommendations for analysing gene expression in metatranscriptomic datasets.

## Introduction

From collecting buckets of seawater to generating gigabytes of genetic information, scientists have undertaken the enormous task of unveiling the microbial eukaryotic world of the oceans (e.g., Karsenti et al. 2011). Which organisms inhabit them? What are their specific ecological roles? Advances in omics techniques have allowed us to move from taxonomic surveys based on the 18S rRNA gene to reconstructing biogeochemical cycles from the expression of genes in the system (Régimbeau et al. 2025). However, this progress has also revealed how difficult it is to disentangle biological signals from noise (McLaren et al. 2019). This manuscript contributes to this effort with a framework for analyzing gene expression in marine protists using metatranscriptomic data.

As the literature has emphasized, marine protists are not just big bacteria (Keeling and del Campo, 2017). Their genomes span a wide range of sizes (Schoenle et al. 2025), and many of their traits cannot be easily linked to the presence nor the expression of single genes. Because of this variation in genome size and the difficulties in gene prediction, sequencing efforts have commonly focused on obtaining a transcriptome rather than a genome, although this is changing with new approaches for single-cell amplification and long-read sequencing. This transcriptome (or the genes predicted from a genome) can then be used as a reference from which multiple metatranscriptomes are mapped, revealing the gene expression and biogeography of the species. This type of analysis can identify genes involved in a particular biological or ecological process (Régimbeau et al. 2025, but see also Jamy et al. 2025). Alternatively, orthologs identified by this approach, or genes with an *a priori* association with a particular process of interest, can be tested for differential expression across the taxa that are potentially transcriptionally active in a set of samples: we can build a phylogenetic tree of the gene from reference sequences and assess how expression varies among the clades present. Establishing the robustness of this variation, however, faces three main problems: the conflation of species abundance and gene expression, the compositional nature of the sequencing data, and the wide range of evolutionary rates among genes (Figure 1).

**Figure 1.**
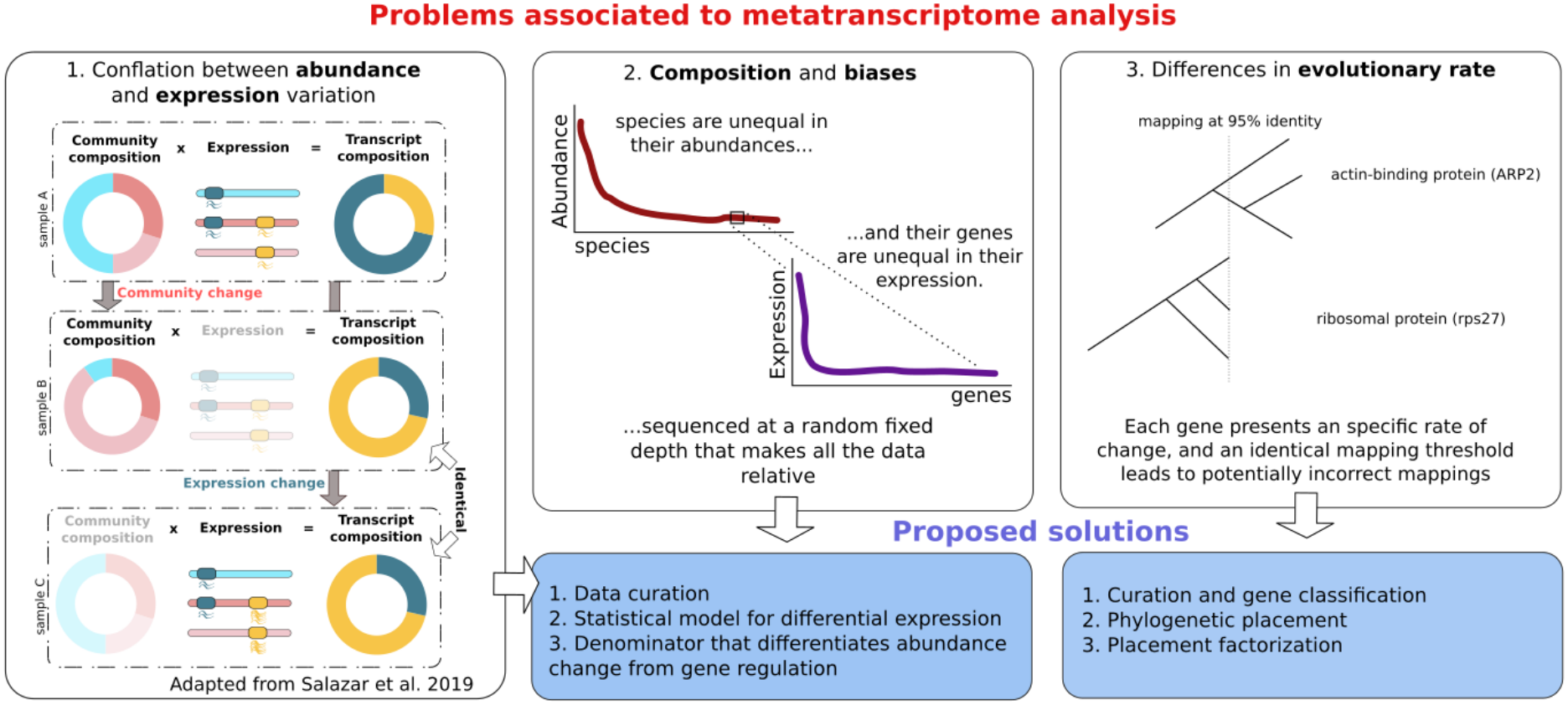
The main challenges associated with metatranscriptomic analysis of a species or of a gene family. Panel 1: Species abundance (i.e., community composition) and gene expression (marked by wiggly lines below their gene loci) are conflated in the transcript composition. For instance, with three species (light blue and both reds) that express two genes (teal and yellow), changing abundances (from sample A to sample B) and changing expression (from sample A to sample C) here result in identical transcript compositions. Panel 2: Both species abundances and gene expressions have rank distributions and multiple biases. Sequencing transcripts at a given depth means that the resulting abundances are compositional in nature, i.e., they can only be interpreted as fractions relative to each other, instead of their absolute values. Panel 3: Each gene evolves a specific rate, such that a fixed mapping threshold can lead to potentially incorrect placements.

First, metatranscriptomic data are simultaneously affected by changes in the abundance of the species that compose a sample and changes in their gene expression. These two processes are thus conflated. A common approach to disentangle expression versus abundance is to compare expression patterns with metagenomic data from the same samples, which are expected to reflect only changes in abundance (Salazar et al., 2019). However, many datasets include only metatranscriptomes, without a paired metagenome.

The second issue is the compositional nature of community omics datasets, meaning that any increase in the abundance of one species will force an apparent decrease in the other species in the community, and vice versa, for a given sequencing depth. In other words, abundances represent fractions of community composition, and cannot be interpreted as absolute numbers without calibration (Czech et al. 2022, Perneel et al. 2025). Moreover, members of a microbial community differ in their abundances, and metatranscriptomes add a second layer of non-uniformity, in which a few genes are far more highly expressed than the rest (Furusawa and Kaneko 2003). In addition, several biases introduced during sample processing distort the true underlying structure of the data (McLaren et al. 2019). For instance, organisms with robust cell coverings, such as thecate dinoflagellates or silicified diatoms, are harder to lyse, which can lead to their under-representation in DNA- and RNA-based profiles relative to their abundance in the environment (Mäki et al., 2017). These processes make differential expression analysis particularly challenging when this bias may affect each sample differently, as is the case in studies that require multiple batches of sample processing, such as *Tara* Oceans. These difficulties increase when we try to connect multiple omics approaches from the same data, such as proteomics, metabarcoding, metatranscriptomics and genomics (López-Escadró et al. 2026, Cohen et al. 2024).

Third, each gene evolves at its own rate (Zhao et al. 2023). Some genes discriminate well between closely related species, whereas others are so conserved that it is not possible to differentiate among species (Krinos et al. 2024). If we assume that mapping metatranscriptome reads resolves all genes at the same taxonomic level, we risk misattributing expression: reads from conserved genes may map ambiguously across related taxa, whereas reads from fast-evolving genes may fail to map to the reference at all.

In this paper, we propose approaches designed to correct for the three main issues described above in two common types of analyses: (i) interrogating a species of interest to identify differentially expressed genes within its genome and (ii) interrogating a gene or pathway of interest across multiple species.

## Results and Discussion

We present case studies that illustrate two main paths that are typically followed for analysis of protist metatranscriptomic data. The first path, the taxon-centric analysis, focuses on a species of interest and asks how its gene expression changes along an environmental gradient of interest. Expression is normalized within that species’ own transcriptome, so the changes reflect gene regulation and not shifts in its abundance. In the taxon-centric analysis, we provide examples for two species with different characteristics: one is *Pelagomonas calceolata,* one of the most abundant algal species in the ocean, growing in low light and iron-poor regions, whose gene expression in metatranscriptomic data has already been thoroughly explored (Guérin et al. 2022, Guérin et al. 2025). The second example species is *Florenciella parvula*, a dictyochophyte known for its phago-mixotrophic (photosynthetic and phagotrophic) lifestyle (Li et al. 2020, Edwards et al. 2023) that is generally less abundant than *P. calceolata*. There are multiple available transcriptomes from sister species of *F. parvula*, allowing us to determine the taxonomic resolution of sequences mapped to its transcriptome.

The second path, the gene-centric analysis, focuses on potentially environmentally-regulated genes in all species present in a set of samples, establishing the response of the whole eukaryotic community along an environmental gradient. We show how changes in expression can result from transcriptional regulation, from changes in which taxa are present, or from both, and how to tell these apart. We present an initial case study recapitulating previously-studied expression regulation of flavodoxin across an iron gradient (Graff van Creveld et al. 2023), followed by two additional example gene families: nitrate and silicon transporters.

Together, the taxon-centric and gene-centric paths encompass the main decisions to be taken in a differential expression analysis of protists: how to define the unit of analysis, how to normalize, and how to interpret the resulting fold changes.

### A brief illustrative example of taxon-centric and gene-centric paths: Pelagomonas calceolata and iron concentration

To introduce the reader to the general concepts of taxon-centric and gene-centric analyses, we begin with a brief motivating example of *P. calceolata* that has previously been explored in the literature (Guérin et al. 2022, Guérin et al. 2025). In the taxon-centric analysis, we measure the regulation of its transcriptome with respect to changes in iron conditions, quantifying how gene expression changes accordingly (Figure 2, left panel). Throughout this manuscript we used data from the *Tara* Oceans circumnavigation (Sunagawa et al. 2020). The approach is based on using housekeeping genes as a proxy for species abundance to differentiate changes in expression from changes in abundance, using a statistical approach designed for compositional data (see below and Material and Methods). Each estimate of differential expression is the fold difference of the ratio between the analysed gene and the housekeeping genes in comparison to estimates of iron concentration. For simplicity, iron concentration is separated into two categories: low (<0.5 nmol per liter) and high (>0.5 nmol per liter). When the fold change is high, the gene is upregulated in high iron concentrations, whereas a negative log_e_ fold change indicates that the gene is upregulated under iron-poor conditions.

**Figure 2.**
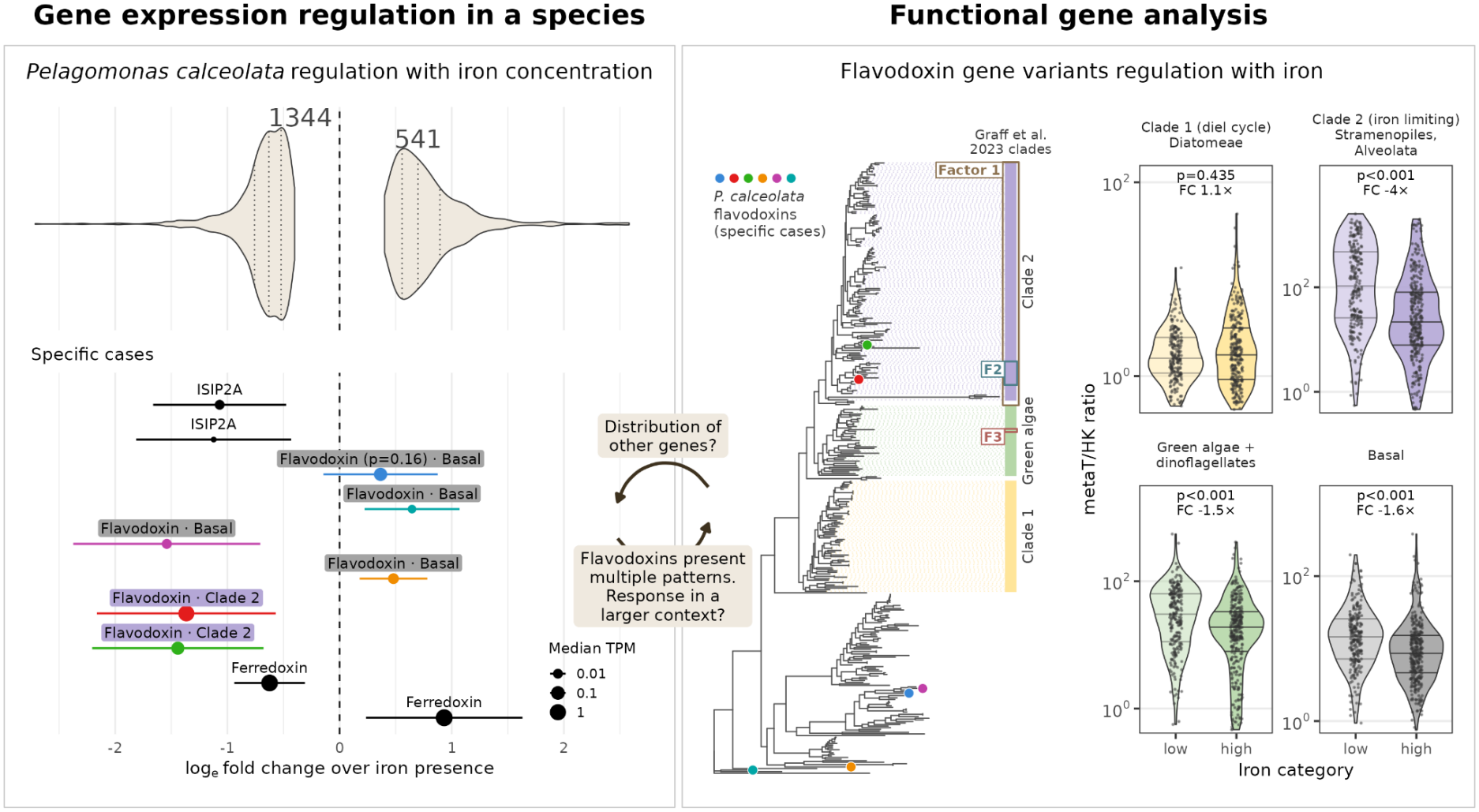
Left. An analysis of differentially regulated genes in Pelagomonas calceolata across 218 metatranscriptomic samples with accompanying environmental data. The violin plot (upper panel) shows the distribution of estimated effect sizes for all significantly differentially expressed genes (p ≤ 0.01), with selected genes of interest highlighted in the lower panel. The horizontal axis is the estimated log_e_ fold difference in gene expression between high and low iron concentration, relative to log fold-differences in housekeeping genes’ expression. Right. Flavodoxin phylogenetic tree, with clades annotated based on Graff van Creveld et al. 2023, and differential expression calculated by placement factorization (first factor marked by the brown box, comprising clade 2 and the other boxes). The violin plots present distributions from each clade. The colored dots correspond to the P. calceolata sequences from the previous plot.

Out of 7,458 *P. calceolata* genes, 1,885 show significant differential expression *(p ≤ 0.01)* between low and high iron concentrations. A total of 1,344 genes are downregulated under high iron, including ISIP2A, genes related to taurine metabolism, peptidases, and flavodoxin. The estimated log_e_ fold differences range from -2.71 to -0.40 (15-fold and 1.5-fold decreases, respectively), with the strongest downregulation in chlorophyll-binding proteins. The remaining 541 differentially expressed genes are upregulated, including ferredoxins. Among the multiple *P. calceolata* flavodoxin paralogs, we observe multiple patterns, from downregulation to no significant changes. The analysis of gene families and potential paralogous sequences leads to the second type of analysis we present, that of a single gene family across eukaryotic diversity, using as references the EukProt database supplemented with sequences found in the literature (Graff van Creveld et al. 2023).

In this specific example investigating variation in iron concentration, we use the MATOU gene catalog (Carradec et al. 2018, Pierella Karlusich et al. 2025) of non-redundant assembled genes from *Tara* metatranscriptomes. Metatranscriptomic sequences corresponding to flavodoxin can be placed at any location on a previously-built reference phylogenetic tree, and a likelihood can be evaluated for each possible placement. Each placement can be contextualized with its ratio between expression and a proxy for abundance, in our case the housekeeping gene expression, allowing us to establish how upregulated or downregulated the specific sequence is in that sample. We can apply the placement factorization algorithm to these ratios (Czech and Stamatakis 2019), which in our case study allows us to find which edge (dividing the tree in two subtrees and calculating a balance) presents the most explanatory power for the variation in iron concentration. Subsequent edges can be explored in descending order of their explanatory power. A given clade or species can be included in multiple factors if it is present within the subtree descending from another edge, as factors can be nested.

The results highlight factors that are related to environmental variable(s) of interest (in this example, iron concentration). The first factor with the highest explanatory power encapsulates a large clade containing both the flavodoxin paralogs found in *P. calceolata* and the clades observed in Graff van Creveld et al. 2023, which also analysed this specific question (highlighted in purple, Figure 2). This clade includes diatoms, dinoflagellates such as *Karenia,* and haptophytes such as *Gephyrocapsa pseudohuxleyi* (*Emiliania huxleyi*), with an estimated fold difference of -4 (Wilcoxon test, p < 0.001). The second subclade is composed of dinoflagellate species such as *Prorocentrum* and archaeplastids such as *Gracilaria*, with an estimated fold difference of -1.5. In the other parts of the phylogenetic tree, we find the clade with the regulation of the diel cycle (clade 1, yellow), without a significant difference, and other basal sequences, with a varied response to iron concentration.

This example illustrates the types of results that can be generated with the taxon-centric and gene-centric paths of metatranscriptomic expression analysis. The subsequent sections of the paper contain a detailed discussion of how these two complementary approaches function and how to interpret their results.

### The taxon-centric path: how specific is a species analysis?

The taxon-centric analysis of a target species begins with the sequences of its genes, either from a transcriptome or a genome, as well as the transcriptome and genome sequences from closely related species, and those of one or more outgroups. Together, these will be used to distinguish taxon-specific read mappings from those that may belong to other species. Recent single-cell and metagenome-assembled genome collections (Delmont et al. 2022, Alexander et al. 2023) and genome and transcriptome databases such as EukProt (Richter et al. 2022a) are useful to retrieve transcriptomes and genomes for this task.

For our in-depth example of the taxon-centric path, we focus on the target species *Florenciella parvula*. In a pairwise average amino acid identity (AAI) comparison among closely related available *Florenciella* transcriptomes and genomes, with *P. calceolata* as an outgroup, we observe that *F. parvula* is closely genetically related to *Florenciella* spp. RCC1587 and RCC1693, with AAI values of 0.93 and 0.90, respectively (Figure 3A); in this example, these three will thus be considered as closely-related sister species. In contrast, the AAI of *F. parvula* and RCC1007 is 0.79, more similar to the values from the three metagenome-assembled genomes (MAGs) recovered by Delmont et al. 2022 (although MAGs, by their nature, may be partial); for the purposes of this example, we thus consider RCC1007 and the three MAGs to be more distantly related but within the *Florenciella* genus. Next, using *F. parvula* as the reference, we can evaluate how many reads from a metatranscriptomic sample map to the same gene in different species; we refer to this quantity as crossmapping (Figure 3B). For example, the gene ranked 24th in expression in *F. parvula* has 7,817 reads crossmapped to RCC1007 and 2,238 reads without crossmapping, i.e., 77% crossmapping. A high crossmapping can therefore indicate the difficulty of distinguishing among closely-related species or ecotypes.

**Figure 3.**
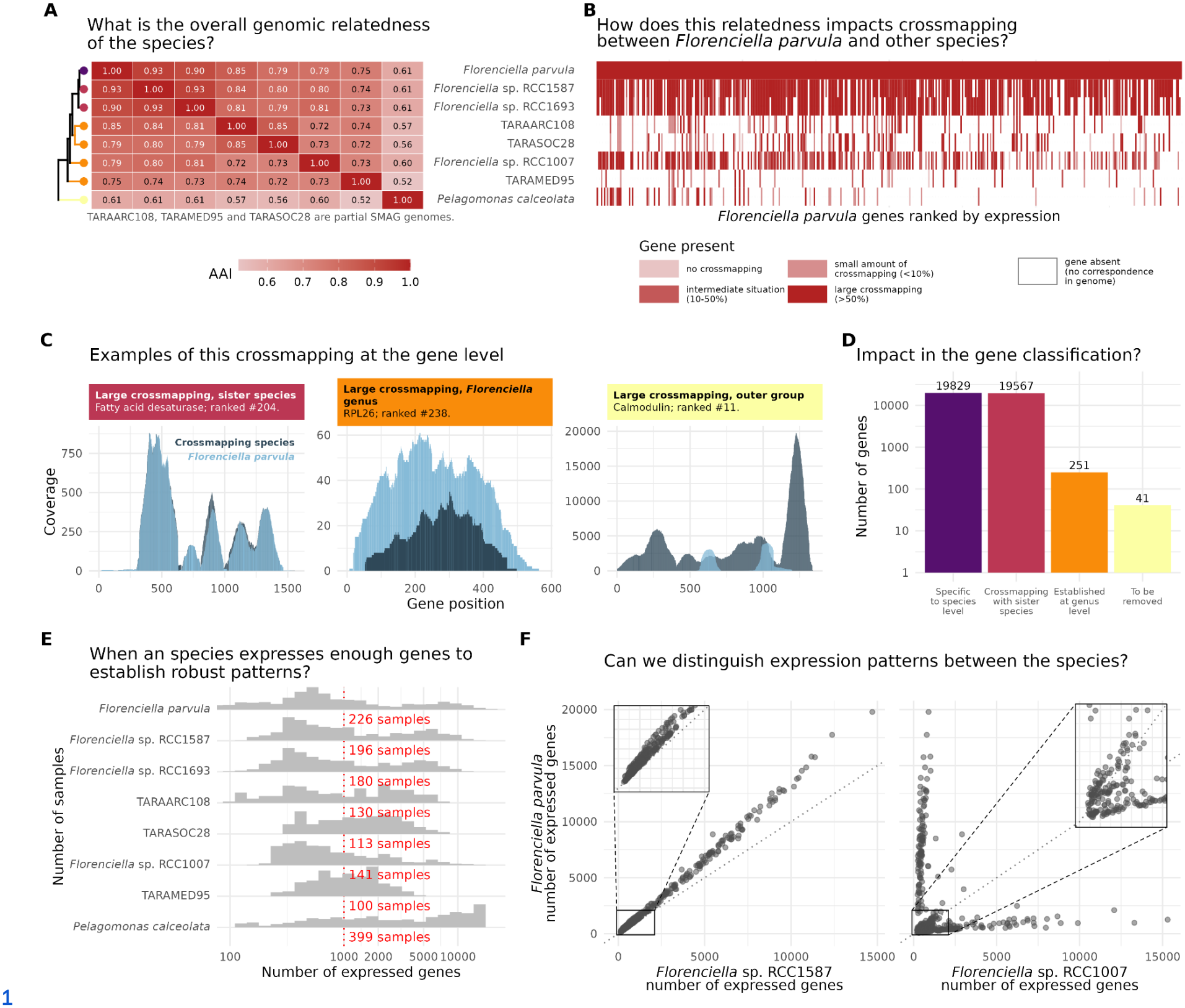
A workflow to establish specificity of a target transcriptome in metatranscriptomics. **A.** Heatmap displaying the average amino acid identity among Florenciella and outgroup transcriptomes, with a dendrogram generated through hierarchical clustering. The dendrogram is colored following the panel D categories. **B.** Evaluation of how these genetic similarities impact the mapping of metatranscriptomes to different species, measured by the amount of crossmapping (the same reads mapping to different species) between Florenciella parvula and the other species. The vertical axis represents species and the horizontal axis are the expression-ranked genes (left = highest median expression) from F. parvula and their amount of crossmapping, displayed by color intensity. Absence of color indicates that either the gene is absent (identifiers beginning with TARA are potentially incomplete MAGs) or that the genes do not present enough sequence homology to be detected. Only the top 400 most expressed F. parvula genes are displayed. **C.** Examples of crossmapping between Florenciella parvula (light blue) and other species (dark blue). The vertical axis is the read coverage, and the horizontal axis the position within the gene. **D.** Classifications of genes into four categories based on their crossmapping: genes detected only in the target transcriptome; genes detected only in the target and its sister species; genes with mapping shared at the genus level; and genes to remove because they present large crossmapping with the outgroup species. **E.** Histogram of the number of expressed genes over all the samples. The vertical line marks 1,000 genes being expressed, with the number of samples presenting more than 1,000 genes in red. **F.** Relationship between the number of genes expressed in one sample of Florenciella parvula (vertical axis) and two other species (horizontal axis). The dotted line is the 1:1 relationship.

As expected, the distribution of genes showing crossmapping among closely-related species follows their AAI similarity, but many genes of *P. calceolata*, the outgroup, also have a large amount of crossmapping. This class of genes (Figure 3C, left) contains conserved regions in multiple taxa, resulting in high read coverage. These genes stand in contrast with genes that only crossmap at the genus level, or with sister species, or with mappings specific to the species (Figure 3C, middle and right). When we classify the genes based on these four different categories (Figure 3D), we find 41 genes crossmapping with *P. calceolata*, which can be removed from further analysis since the mapping is non-specific. We also find 251 genes with crossmapping among all species except *P. calceolata* and 19,567 that crossmap with RCC1587 and RCC1693. This means that if any samples contain more than one *Florenciella* species, the expression of any one species, especially those that are more closely related, could be overestimated. Finally, we find that roughly half of the genes are specific to the target transcriptome (19,829).

These differences in crossmapping levels demonstrate that a threshold for the minimum number of genes present is required to consider a reference species to be truly present in a sample (Figures 3E, F). Based on distributions of genes detected across samples, we suggest a threshold of 1,000 genes, with a more conservative threshold of 2,000 genes (see below). Below this threshold, the expression detected may result from non-specific crossmapping (or the target species may simply be largely absent from the sample). Each *Florenciella* transcriptome is detected in many samples, but many of these have only a low number of genes detected. Different representatives of the genus in our reference set are present in 100 to 226 samples over multiple metatranscriptomic datasets. The comparison between the number of expressed genes between two species (Figure 3F) reveals that *Florenciella parvula* presents more expressed genes in the same set of samples than does RCC1587. This comparison can allow us in some cases to distinguish which species is truly present in the environment, in this case, *Florenciella parvula*.

We also observe that the ecological niche of RCC1007 is quite different from that of *F. parvula*: *F. parvula* is found in polar latitudes, whereas RCC1007 is detected in the Arabian Sea and the Pacific Ocean (Supplementary Figure 1). With the RCC1007 comparison, we observe that with a threshold of detection between 1,000 and 2,000 genes, their transcriptomes are indistinguishable due to crossmapping, rendering any analysis difficult. The criterion is subjective from this data and could change for other species. Overall, crossmapping and gene detection comparisons allow us to establish which samples contain enough information to gain valuable ecological insights such as differential expression, and to classify each gene by the taxonomic rank at which it can be reliably detected.

Two alternative approaches can be applied to correct for the effect of crossmapping. The first one is competitive recruitment. By mapping reads versus all target transcriptomes simultaneously (rather than mapping against each one individually), we can allow the mapping algorithm to establish the origin of each read according to its scoring criteria. This procedure is standard in analyses focused on metagenomics (Delmont and Eren 2018, Evans and Denef 2020), but it has two potential shortcomings: first, if the target sequences are identical, read mapping weight would simply be distributed among them, and second, if the scoring criteria are inconsistent with the evolutionary histories of the target genes, incorrect read mappings could occur. A second alternative approach is to perform the assembly of the metatranscriptome of each sample individually and map the reads from that sample to estimate expression. Although this approach can theoretically identify exactly the transcriptomes present, it requires significantly more computational resources than a read mapping analysis, and it also relies on the ability of the assembly protocol to differentiate among potentially closely-related transcriptomes. Moreover, it is important to highlight that in many situations the species in the samples may not be present in reference transcriptome or genome datasets, and for these reasons it is also interesting to incorporate metagenomic data, even if these are sometimes incomplete datasets (Delmont and Eren et al. 2018, David López-Escardó et al. 2026).

### How to separate changes in gene expression from changes in abundance

After establishing thresholds for eliminating crossmapped genes and discarding samples in which expression cannot be reliably detected, we can explore ecological questions. In the brief example above, we examined how *Pelagomonas calceolata* regulates its gene expression in relation to iron concentration. To evaluate the specificity of this relationship, we have to be able to isolate it from other potential influences on gene expression and to generate a statistical model that captures it adequately. Global-scale sampling efforts such as *Tara* span multiple oceans and contain substantial variability in community composition. Different species are subject to numerous differential biases which can distort the final structure observed in the data (as discussed in McLaren et al. 2019). Common approaches that measure differential expression, such as DESeq2 (Love et al. 2014), assume that the abundance of the target species does not change among samples. In contrast, approaches for the analysis of metatranscriptome data must account for this variation among conditions.

To disentangle changes in gene expression from changes in genome abundance, we propose estimating the fold-difference in gene expression *per unit genome abundance*. To achieve this, we adapt the method of Clausen et al. (2026) for the setting of paired metatranscriptome and metagenome data, and assume that the fold-difference in the expression of housekeeping genes corresponds to genome abundance changes and not by environmental gradients. This approach can disentangle gene expression regulation from simple changes in species abundance across an environmental gradient and accounts for differential detectability of both genes and genomes. Details are given in Supplementary Information 1 (section 1).

The above approach applies when both metagenomic and metatranscriptomic data are available for the same set of samples and the target species is abundant enough to be reliably detected in metagenomic data. If these two criteria are not fulfilled, we instead need to find a proxy for genome abundance to use in the model. As we describe next, we find the expression of certain housekeeping genes to be a good proxy. This provides support for a second adaptation of Clausen et al. (2026) to the setting where only metatranscriptome data is available, without accompanying metagenome data. Details of the adaptation are given in Supplementary Information 1 (section 2).

We therefore evaluated whether the expression of a set of potential housekeeping genes can act as a proxy for abundance (Figure 4) by testing their expression in metatranscriptomic data relative to their read mapping counts in metagenomic data from *P. calceolata*, which is highly abundant in the open ocean (Guérin et al. 2022). We created two sets of comparisons: drawing 60 genes at random from the full set of genes in the transcriptome (less than 25% genes shared in subsets; see Supplementary Figure 2) versus drawing only from the set of potential housekeeping genes. From the random gene selection, we calculated the geometric mean of expression and compared it to the corresponding metagenomic read mapping relative abundance in each sample (Figure 4, right). We observed that there is a clear gap in predictive performance between the two groups (median difference in correlations = 0.22). Generally speaking, therefore, we can establish that the housekeeping gene subset is more predictive of species abundance changes than a randomly selected set of genes.

**Figure 4.**
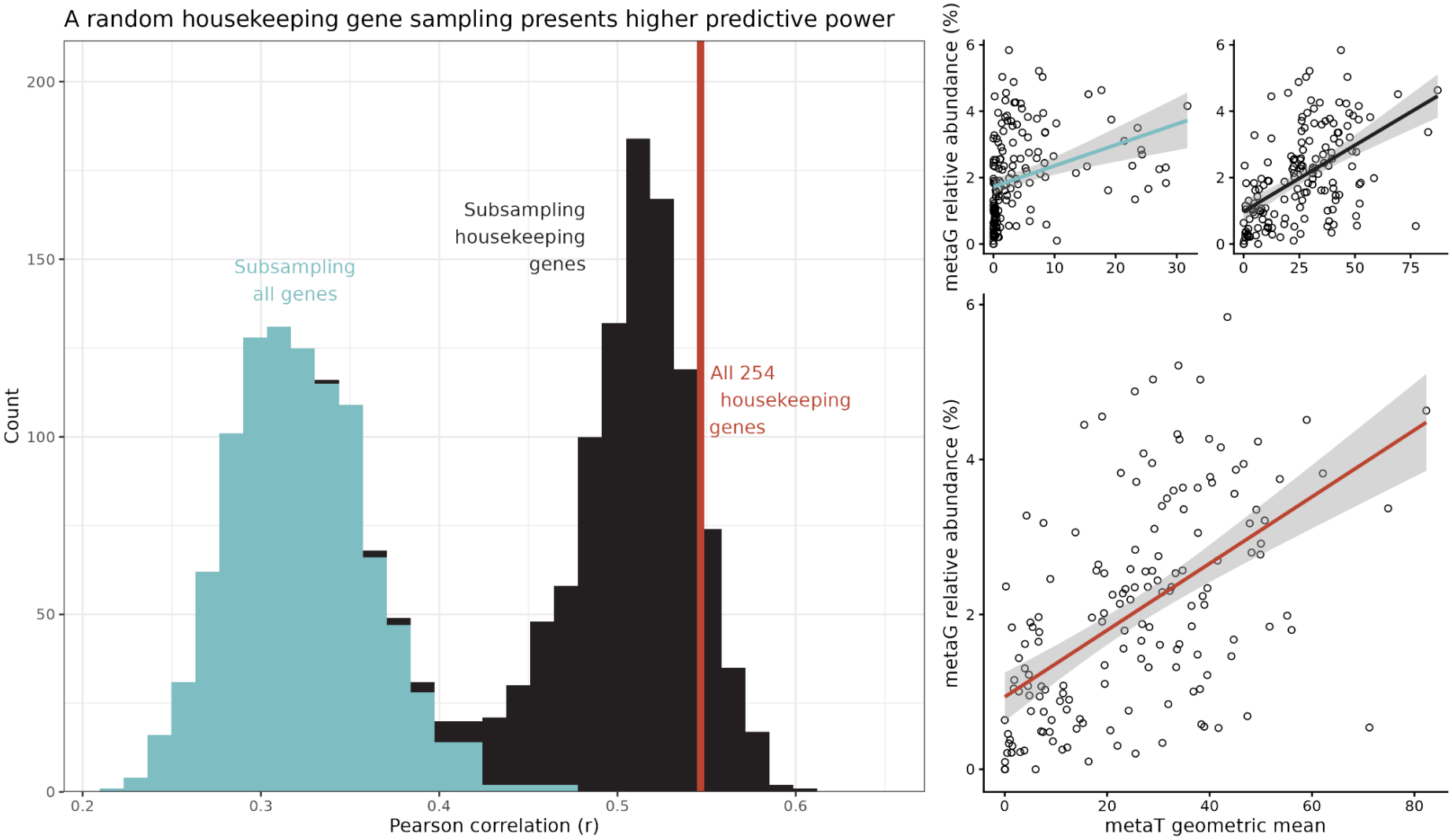
Left. Histograms of the adjusted R^2^ in a model for metagenomic relative abundance using the geometric mean of gene expression based on either a random subsampling (n=60) of either all genes or of housekeeping genes in P. calceolata. The red line shows the result for all 254 housekeeping genes. Right. Individual examples of regressions from the histograms on the left, one for each distribution (top, the line color indicates source distribution) and the regression with all the genes (bottom). There is one point per sample, the vertical axes are the metagenomic relative abundance of P. calceolata, and the horizontal axes are the geometric mean of the expression of selected genes.

The *P. calceolata* transcriptome contained 254 out of the 318 potential housekeeping genes characterized in this study. Analyzing this set of genes, we did not find specific gene functional enrichments at either the lowest or highest predictive values (Supplementary Figure 3). This suggests that the predictive pattern arises from the collective behavior of the genes rather than individual gene characteristics. Additionally, the predictive performance varied significantly depending on the number of randomly selected genes. For instance, using 30 genes instead of 100 resulted in reduced overall predictive power (Supplementary Figure 2). To determine whether the ability of the housekeeping gene set to reflect abundance was limited to *P. calceolata*, we also examined this trend in other species, such as *Bathycoccus prasinos.* The results are comparable but showed less distinction between random gene vs. housekeeping gene distributions, possibly due to the much lower average relative abundance of the *B. prasinos* genome (Supplementary Figure 4). Overall, we determined that no single gene or combination of genes serves as a superior predictor for abundance changes when evaluated in comparison to metagenomics; instead, including a sufficient number of genes is crucial. In the case of the analysis for *P. calceolata* above (Figure 2) we used therefore all the annotated housekeeping genes. Together, these results support the combined housekeeping-gene signal as a useful, albeit imperfect, proxy that can be used in both taxon-centric and gene-centric analyses when paired metagenomes are unavailable. When possible, its performance should be assessed for each lineage and dataset.

### Gene-centric analysis: the phylogenetic placement approach and its properties

Alongside the transcriptome-wide characterization of gene expression variation in a species, it is also relevant to examine individual gene families and their expression patterns across environmental gradients. This will provide insights into the functional roles of these genes within each species and reveal clade-specific functional patterns. Which samples, specific sequences, and methodological approaches to select for a gene-centric analysis depend entirely on the scientific question raised. Building upon the flavodoxin example presented in the illustrative example above, we conducted analogous analyses on a nitrate transporter (*NRT2*) and a silicon transporter (*SIT*), both of which are candidates to be regulated by local environmental conditions (hereafter referred to as environmentally-regulated genes). Additionally, we applied phylogenetic placement to assess the 318 potential housekeeping genes using multiple descriptive statistics to elucidate their diversity and evaluate their utility as proxies for abundance in differential expression analyses (Supplementary Table 1).

The housekeeping genes present a range of cellular functions, from ribosomal proteins to chaperones and DNA replication (Figure 5). To estimate the phylogenetic distribution of their gene expression in a given metatranscriptomic dataset, we perform maximum-likelihood phylogenetic placement (Czech et al, 2022) of sequences of the gene that are present in the dataset in a tree constructed from reference sequences for the gene. Each candidate placement of the input sequence on the tree produces a score, which provides evidence for the possible origin of that sequence. This approach is advantageous because the species present in a given metatranscriptomic sample may not be present among the reference sequences, which are found at the tips of the tree. Sequences not matching a reference sequence can instead be located at an inner branch of the tree.

**Figure 5.**
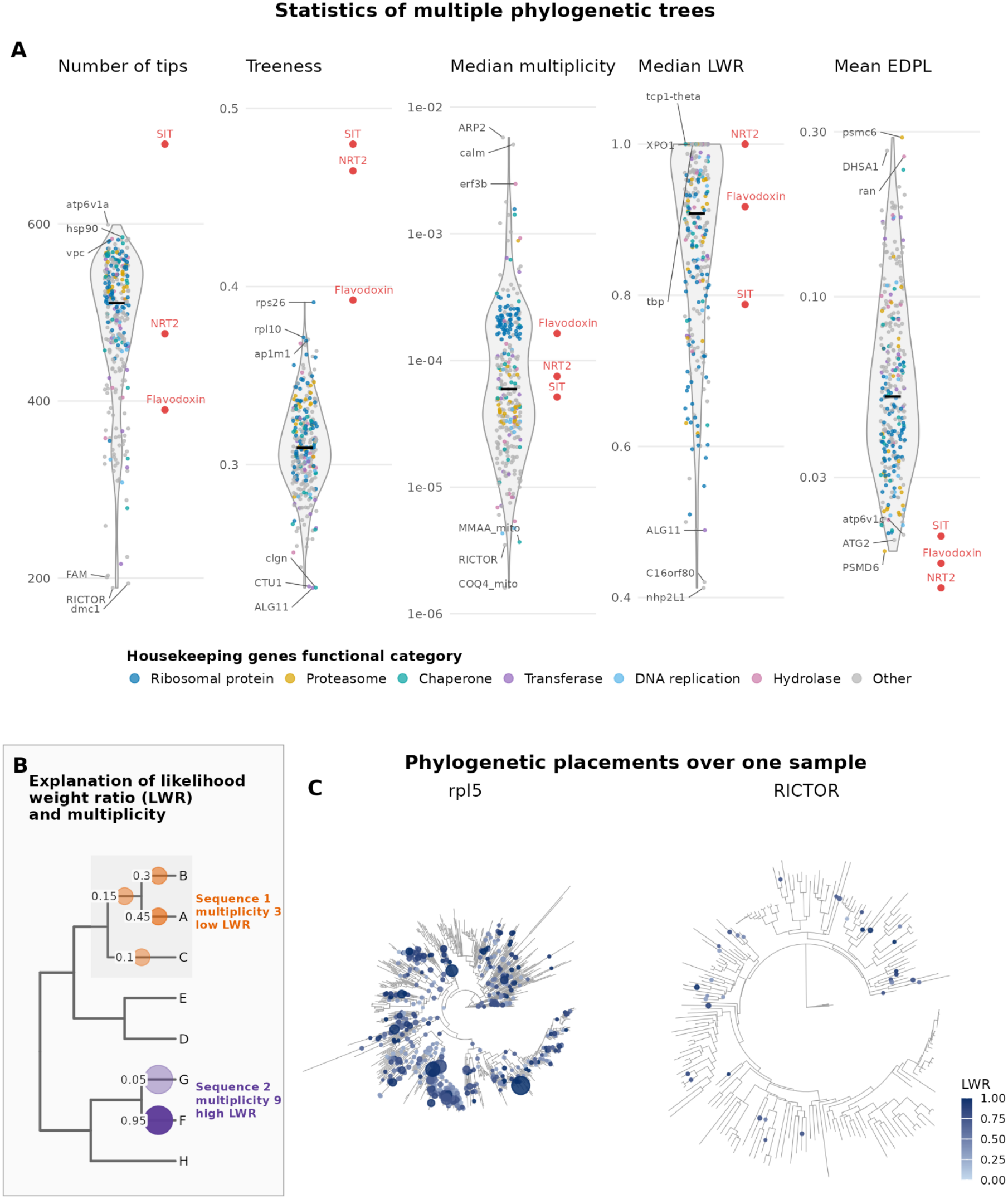
Aspects of the reference phylogenetic trees for the putative housekeeping and the environmentally-regulated gene set, and examples of their metatranscriptomic expression distributions. **A.** Violin plots of the number of tips in the per-gene reference phylogenetic trees, the treeness (internal branch length divided by total branch length), the median multiplicity of the expression levels, the median likelihood weight ratio of the top-scoring placement location, and the mean expected distance between placement locations (EDPL). Housekeeping gene functional categories are highlighted in different colors, and the three environmentally-regulated genes are highlighted in red to the right of each violin plot. **B.** An example tree to explain two characteristics of sequence placements, shown for two hypothetical sequences: The likelihood weight ratio (LWR) per placement location of a sequence is a confidence measure in the placement; here, the top-scoring location has a low LWR of 0.45 for Sequence 1, and a high LWR of 0.95 for Sequence 2. The multiplicity corresponds to how often a sequence is present; typically this is its abundance, and here we use it for the expression levels. **C.** Phylogenetic tree examples displaying the placements of one sample for two housekeeping genes, rpl5 and RICTOR. The blue color scale reflects the likelihood weight ratio of placements and the size of each circle, their multiplicity.

Based on 615 species present in the source database, the median number of tips present per housekeeping gene was 511 (range 189-599 species). The genes with the highest number of species present carry out core cellular functions, such as *hsp90* (a heat shock protein) and *atp6v1a* (the catalytic subunit of an ATPase), that are highly conserved. On the other side, presenting a low number of species, we find genes like *RICTOR*, *dmc1* and *FAM*. Some of these genes are clade-specific, and others present low transcription levels, making it more difficult to recover them from transcriptomes assembled with low sequencing depth. The three environmentally-regulated genes present more variation in the number of tips, such as *SIT*, which contains duplication events coupled with gene fusions in the same species (Marron et al. 2016). Housekeeping genes showed a generally uniform treeness (the internal branch length divided by the total branch length), with a small deviation around 0.31. The environmentally-regulated genes however presented a higher treeness, with values between 0.39 and 0.41, due to duplications and horizontal gene transfers.

In addition to statistics of the reference trees themselves, we can also evaluate genes in terms of phylogenetic placements of the set of metatranscriptomic samples we analyzed (581 samples). We explored two alternative sources of sequences for placement: either sequence reads directly from each metatranscriptome, or assembled sequences from the MATOU gene catalog (selected via HMM search, see Material and Methods below) with genes quantified by read mapping in each sample. Through comparing both approaches, we concluded that each has specific strengths (Supplementary Figure 5), and we selected MATOU placement as the main approach. Two main statistics of the set of read placements for a gene are expression levels (here represented as the multiplicity of the placements) and the likelihood weight ratio (LWR). Some genes have expression levels orders of magnitude higher than others, such as the *ARP2* complex, associated with actin nucleation, as well as calmodulin and *erf3b*, associated with calcium regulation. More generally, ribosomal proteins exhibit an overall expression above the median, with the majority of other functional classes below the median expression. Mitochondrial genes, such as *COQ4* or *MMAA*, exhibit the lowest levels of expression. The three example environmentally-regulated genes we tested present a level of expression close to the median for housekeeping genes.

The likelihood weight ratio gives a complementary perspective, allowing us to estimate the overall uncertainty for each phylogenetic tree (Figure 5B). The median of median LWR values is ∼0.9, with some genes presenting most placements at a single edge (LWR = 1), such as the TATA box protein gene, *XPO1*, or the nitrate transporter. There is however a tail of genes with more uncertainty in the placements, enriched in ribosomal genes and others like *ALG11*, *C16orf80*, and *nhp2L1*. For these genes, the protein sequences are short, with fewer tips in the tree and this creates poorly-resolved trees and inexact placements. A complementary view, the mean expected distance between placement locations (EDPL), in which higher EDPL reflects more phylogenetic distance among placements for the same sequence, shows us that the environmentally-regulated genes present the lowest values, with the ribosomal proteins being also above the mean.

Next, to estimate how housekeeping genes reflect overall community structure, we compared the overall composition at high taxonomic levels of 18S rRNA barcoding (V4 and V9 hypervariable regions), full metatranscriptomic and metagenomic datasets and the housekeeping genes (Figure 6). Although they are overall generally similar, the distributions present relevant differences. The 18S V4 and V9 markers indicate a higher relative abundance of Alveolates (64.1% and 54.1%) in the 0.8-5 µm size fraction, and in the 180-2000 µm size fraction Rhizaria dominates the community (68%). Metagenomics, on the other hand, presents an enrichment of Haptista (25.7% for 0.8-5 µm) and Stramenopiles, together with Chloroplastida. And finally, both the overall metatranscriptomic structure and the housekeeping median structure follow similar patterns, except for Telonema, which is more abundant in the housekeeping genes. When we examine taxonomy for each housekeeping gene individually (Figure 6B), multiple genes differ from the overall community composition, with 14-34% being dominated by other groups apart from the main taxonomic clades shown here. This result is analogous to what we observed when selecting the housekeeping gene set for *P. calceolata*. There was not a specific set that best captured the abundance patterns but rather the combination of signals followed the overall metatranscriptomic pattern, given that each gene may present distinct biases.

**Figure 6.**
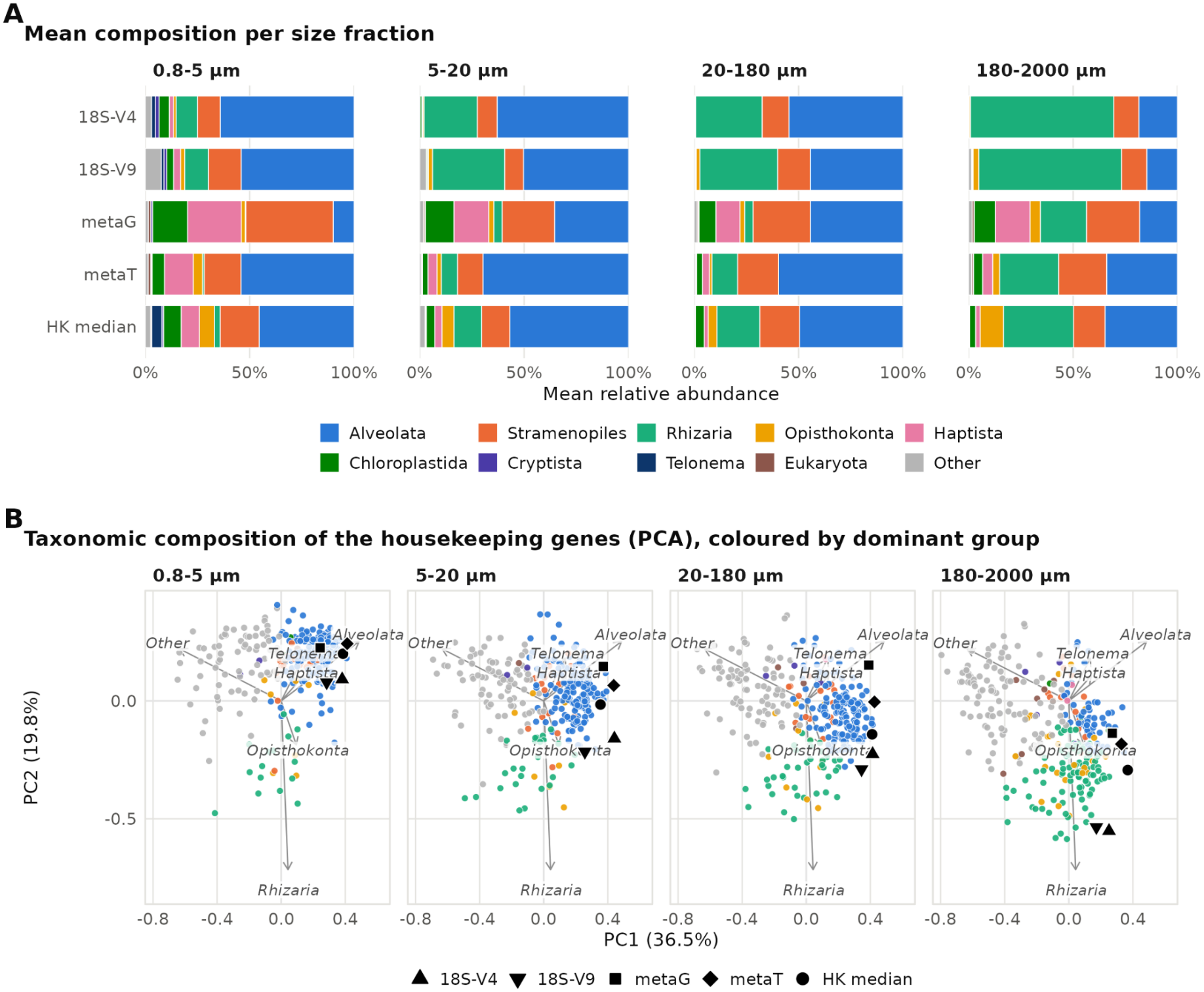
**A.** Average community composition across the same set of samples, as estimated at high taxonomic levels by different data sources. Only samples with all data sources available are compared within a size fraction: 0.8–5 µm, n = 80 samples; 5–20 µm, n = 54; 20-180 µm, n = 100; 180–2000 µm, n = 110. Metazoa are removed. **B.** Principal component analysis of the taxonomic composition of placements of housekeeping genes. Each gene point is colored by the taxon with the highest relative abundance for the gene. The arrows indicate the six main taxon loadings that contribute most to the variation, and other data sources are represented by black points projected onto the axes.

### Gene-centric analysis: placement factorization to determine clade-specific responses to variation in environmental conditions

In addition to the flavodoxin gene examined above, we applied placement factorization (Czech and Stamatakis 2019) to two genes with potential responses to environmental conditions: nitrate transporter (*NRT2*) and silicon transporter (*SIT*) (Figure 7). The placement factorization algorithm evaluates each edge of a tree, which represents a split of the tree into two subtrees, and calculates a balance between them for each sample. The balance expresses a differential in placements across the edge between all samples. It then evaluates how these balances respond to the environmental gradient, calculating a coefficient for each (see Material and Methods).

**Figure 7.**
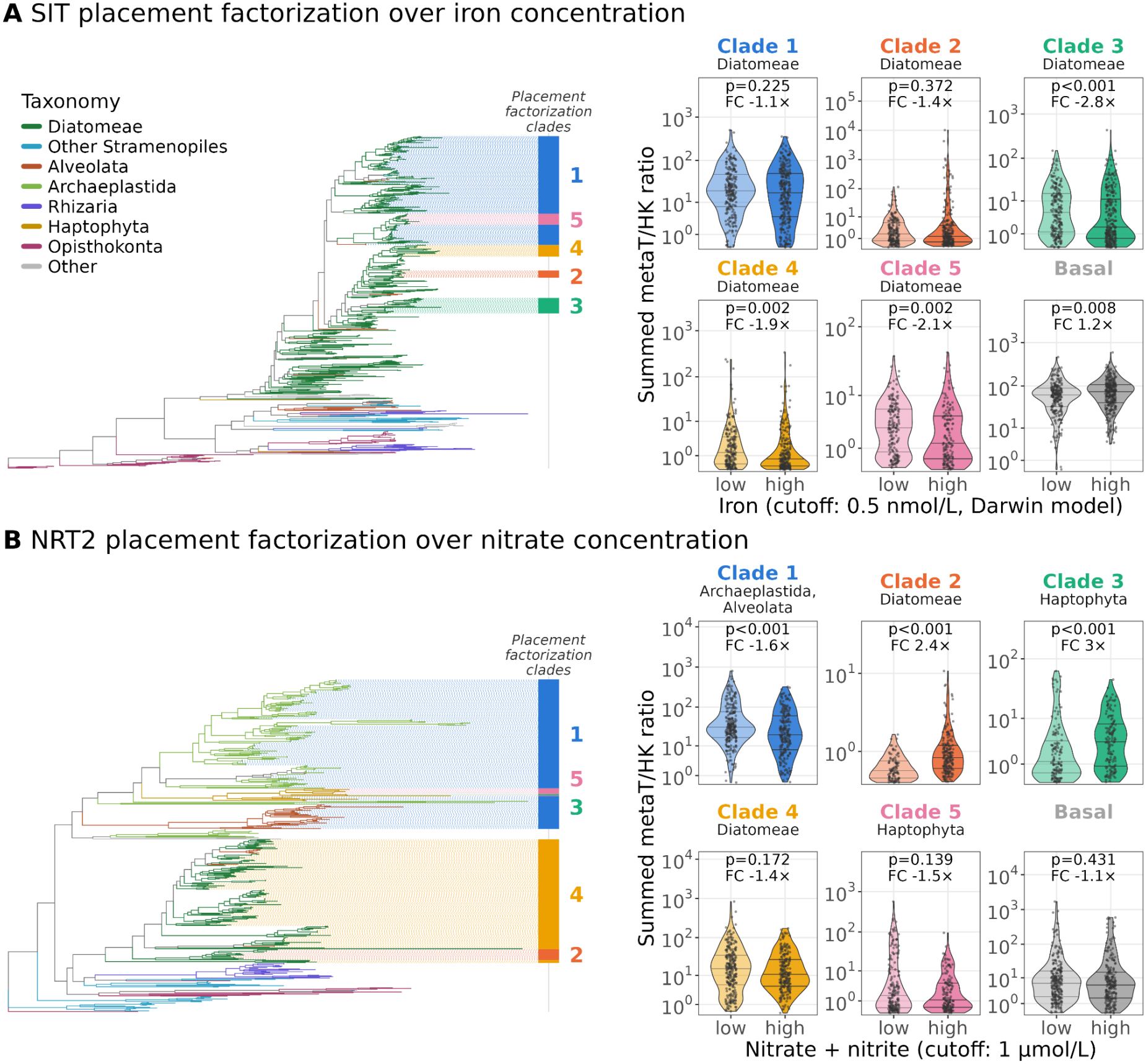
Placement factorization of SIT (A) and NRT2 genes (B). Left. Phylogenetic tree of the gene with the clades identified as differentially expressed in high versus low iron or nitrate + nitrite concentrations. The tree branches are colored by taxonomy. Right. Violin plots of each identified clade’s expression change across individual samples from different environmental conditions. Samples are classified as containing either low or high concentrations. The vertical axes represent expression change estimated as the ratio of target gene (SIT, NRT2) expression versus median housekeeping gene expression, aggregated at the level of the clades identified by placement factorization.

As for single target species transcriptome-wide analysis, we propose the use of phylogenetic tree placements from housekeeping genes as a proxy for abundance. In practice, for each metatranscriptomic placement in the tree, we establish its taxonomy from the tree topology and retrieve the expression of the closest taxonomic rank from the housekeeping genes as the denominator to normalize expression to species abundance. We only consider a denominator reliable when there are at least 20 housekeeping genes expressed in a given sample and 50% of the genes can detect the given taxonomic rank. To test the reliability of this approach, we compare the resulting fold changes between the metagenomic ratio and the housekeeping gene expression ratio for flavodoxin, which is an empirically-tested example in which we can perform direct comparisons (Graff van Creveld et al. 2023). For all clades, the direction and the magnitude of the estimated fold change via housekeeping gene normalization and via metagenomic normalization are similar (Supplementary Figure 6A). Thus, we confirm that the housekeeping gene normalization method recapitulates the ground truth for the flavodoxin gene family.

When paired metagenomic data are unavailable, we therefore propose the use of housekeeping gene expression for normalization. Nonetheless, even when metagenomic data are available, they may not represent the best choice for normalization, as metagenomic data are generally far from saturation and may represent only the most abundant species present in a sample (Richter et al. 2022b). Indeed, for the three genes we tested, only between 15 and 20% of the placed sequences could be quantified in both metatranscriptomic and metagenomic datasets, corresponding to 45% (Flavodoxin), 56% (*SIT*) and 48% (*NRT2*) of the total expression of each gene (Supplementary Figure 7). Moreover, the sequences without corresponding metagenome data carried taxonomic biases, with *P. calceolata*, a highly abundant species, overrepresented in comparison to other groups such as dinoflagellates, which presented a 6.6-fold decrease between the metagenomic and metatranscriptomic data (Supplementary Figure 8). Because these differences influence the reliability of the denominator for normalization when performing placement factorization (Supplementary Figure 6B), we propose housekeeping genes as a preferred proxy for abundance even when paired metagenomic data may be available, especially if the gene tree to be interrogated contains species with low relative abundance in the samples.

For the silicon transporter we evaluated responses to both silicate and iron concentration; the iron response is shown here (Figure 7A; see the supplementary code in data availability for the silicate analysis). Samples are split into low (<0.5 nmol L⁻¹, Darwin model; n = 237) and high iron (n = 325). Four of the five clades detected by the placement factorization method had a higher *SIT*/housekeeping ratio under low iron, but only three are significant. Overall, the higher *SIT*/housekeeping ratios observed in several diatom clades under low-iron conditions suggest a lineage-dependent transcriptional response. They do not, on their own, establish increased frustule silicification: elevated *SIT* transcript levels have also been observed without an increase in cell-specific silica content (Maniscalco et al. 2022).

The *NRT2* placement factorization shows a clear split by lineage and by gene subfamily in how transcription relative to housekeeping genes responded to nitrate + nitrite availability. Most identified clades had a higher *NRT2*/housekeeping ratio under low nitrate (<1 µmol L⁻¹), the pattern expected for high-affinity nitrate transporters induced under N limitation. Of these, clade 1 contains the most sequences, and its expression ratio was 1.6x lower in high nitrate samples (p <0.001), consistent with the expected response of *NRT2* induced with nitrogen scarcity. Both clades 2 and 3 showed the opposite response. Clade 2 contains bloom-forming genera (*Thalassiosira*, *Corethron*, *Proboscia*, *Detonula*, *Thalassionema*), and its ratio was 2.4× higher in high-nitrate waters (p < 0.001), whereas clade 3 contains only *Gephyrocapsa pseudohuxleyi* (*Emiliania huxleyi*) and *Gephyrocapsa oceanica* placements, whose expression was also 3x higher (p <0.001). The remaining *NRT2* diversity in the tree did not change significantly and presented an unreliable denominator since there was no concordance between the metagenomic and metatranscriptomic denominators (Supplementary figure 6B). The coexistence within diatoms of one *NRT2* subfamily up-regulated under low nitrate and another found mainly in nitrate-rich waters points to a role for subfunctionalized *NRT2* paralogs in how diatoms partition nitrogen niches (Busseni et al. 2019).

### General discussion

The two approaches we described provide a robust framework to evaluate gene expression variation in metatranscriptomics datasets (see Table 1 for a summary). By estimating taxonomic resolution of read mappings and accounting for changes in abundance via a normalization approach, this framework helps identify expression patterns that remain interpretable in heterogeneous metatranscriptomic datasets. As techniques, bioinformatic pipelines and contextual knowledge mature, such analyses can turn large metatranscriptomic surveys into testable hypotheses that connect field observations with laboratory experiments, and vice versa (Arif and MacNeil 2022).

**Table 1.**
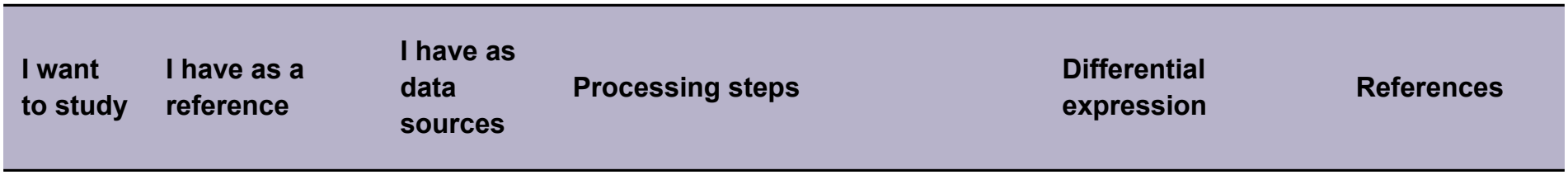
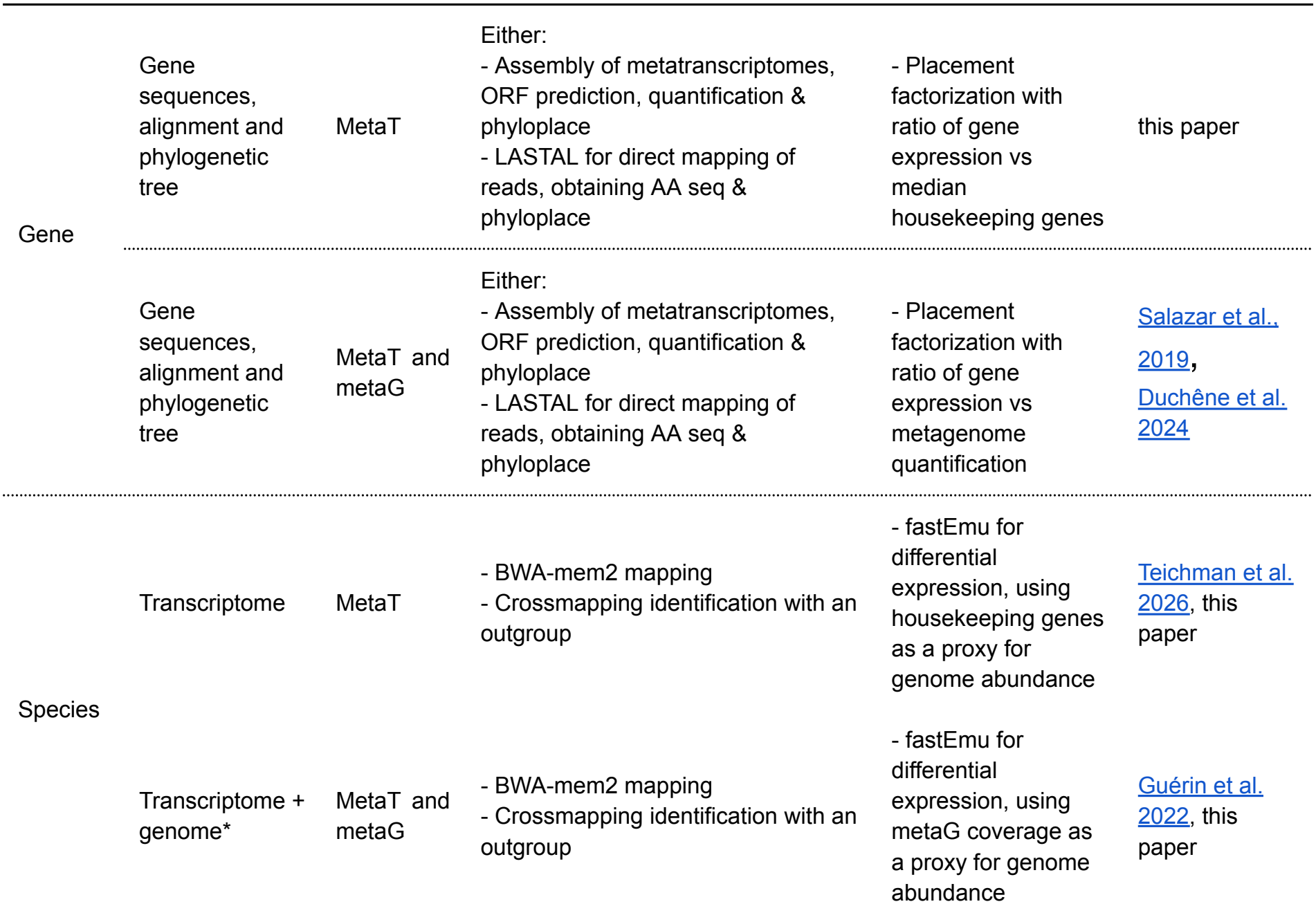
Summary of the described approaches in this manuscript, along with useful references to observe how specific cases have been solved in the literature. Acronyms: metaT=metatranscriptomic reads; metaG=metagenomic reads; ORF=open reading frames; AA seq=amino acid sequences.

| **I want to study** | **I have as a reference** | **I have as data sources** | **Processing steps** | **Differential expression** | **References** |
|---|---|---|---|---|---|
| Gene | Gene sequences, alignment and phylogenetic tree | MetaT | Either:<br>- Assembly of metatranscriptomes, ORF prediction, quantification & phyloplace<br>- LASTAL for direct mapping of reads, obtaining AA seq & phyloplace | - Placement factorization with ratio of gene expression vs median housekeeping genes | this paper |
|  | Gene sequences, alignment and phylogenetic tree | MetaT and metaG | Either:<br>- Assembly of metatranscriptomes, ORF prediction, quantification & phyloplace<br>- LASTAL for direct mapping of reads, obtaining AA seq & phyloplace | - Placement factorization with ratio of gene expression vs metagenome quantification | Salazar et al., 2019**,**<br>Duchêne et al. 2024 |
| Species | Transcriptome | MetaT | - BWA-mem2 mapping<br>- Crossmapping identification with an outgroup | - fastEmu for differential expression, using housekeeping genes as a proxy for genome abundance | Teichman et al. 2026, this paper |
|  | Transcriptome + genome* | MetaT and metaG | - BWA-mem2 mapping<br>- Crossmapping identification with an outgroup | - fastEmu for differential expression, using metaG coverage as a proxy for genome abundance | Guérin et al. 2022, this paper |

The methods proposed here complement recent improvements to perform absolute quantification through the use of RNA standards (Perneel et al. 2025). For previously collected datasets without such standards, the approaches proposed here permit understanding (1) the taxonomic level at which conclusions can be established and (2) how to determine when there is sufficient expression information to draw reliable conclusions. Estimating fold changes as a ratio between change in expression of a target gene versus change in expression of housekeeping genes reduces the influence of biases shared by both the numerator and denominator of the ratio, but it does not eliminate gene-specific mapping biases, differences in detection of individual genes due to their expression levels, or variation in the denominator itself. In addition, metatranscriptomic data comes from samples in which the relative abundance of species is unequal, and the expression of species’ genes is also unequal. As such, fold differences in expression relative to species abundance can be large when species abundances are low, and it is important to consider estimated fold differences alongside raw counts when interpreting results.

Our approach can be applied to answer related but distinct scientific questions. When characterizing the response from a single species with the taxon-centric approach, read mapping and a posterior check of the resolution of that mapping can provide a simple and clear picture of that organism’s expression variation. On the other hand, in the gene-centric approach, a robust tree topology can be explored for functional differentiation among subtrees and samples. In that context, our approaches can be considered an extension of previous literature dealing with similar issues (Risso et al. 2014, Evans et al. 2018) but extending them to the heterogeneous conditions of the natural environment.

## Materials and Methods

### Housekeeping gene definition

We use a set of candidate housekeeping genes as an internal reference for the transcriptional signal of each lineage. This reference may track changes in lineage abundance but can also vary with cellular activity and physiological state. We define housekeeping genes as those that are functionally linked to cellular maintenance and stable in expression; this also makes them more likely to be essential and conserved (following Joshi et al., 2022). In practice, the set of housekeeping genes in any given organism represents those whose expression changes in tandem across many samples and therefore is a reflection of the abundance of active cells. Although we expect that, in general, roughly the same set of housekeeping genes will be present in most species across the eukaryotic tree of life, each lineage may have evolved its own set of genes for basic cellular activity. In these cases, we present approaches to define lineage-specific housekeeping gene sets based on metatranscriptomic expression levels. In this study we focused on a set of candidate housekeeping genes, selected for conservation and presence in single copy across most eukaryotes, from Strassert et al. (2021) (Supplementary Table 1).

### Expression evaluation for a single species

To measure the gene expression of a specific species’ entire transcriptome across samples, we mapped samples from multiple experiments and campaigns (Supplementary Table 2) using a newly created Nextflow (Di Tommaso et al., 2017) pipeline. We will use species and transcriptome interchangeably from now on, although we understand that there may be both ecotypes and strains within species that express their transcriptomes in distinct environmental patterns. The pipeline initially uses sourmash v4.8.4 (Brown and Irber, 2016) to assess that at least 50 kilobases of the transcriptome are present in the metatranscriptomic sample. If that is the case, the sample is quantified using BWA-mem2 v2.2.1 (Vasimuddin et al., 2019). We next filter the BAM files using msamtools v1.1.3 (Arumugam, 2023), retaining all reads with at least 95% identity. As supplemental material we compared this alignment result to the direct quantification with Salmon v1.10.1 (Supplementary Figure 9, Patro et al., 2017). We annotated the transcriptomes using eggNOG-mapper v2.1.2 (Cantalapiedra et al., 2021).

### Statistical analysis for transcriptomes

Initially, we compared multiple species transcriptomes using average amino acid identity through sourmash. We also checked the individual fate of each read from the BAM files to establish the crossmapping categories: large crossmapping (>50% reads crossmapped), intermediate crossmapping (10-50% reads crossmapped), little crossmapping (<10%) and no crossmapping. Based on how this crossmapping happened between the transcriptomes, the genes are classified as follows: genes to be removed because they crossmap with the outlier species; genes established at the genus level (large crossmapping with all transcriptomes from the genus); large crossmapping with sister species and specific at the species level. We also evaluated the coverage distribution of some genes as examples using msamtools.

To evaluate the differential expression of a specific transcriptome, we based our statistical modelling on modifications of the work of Clausen et al., 2026, (for a detailed explanation and justification, see Supplementary information 1). Two approaches are considered: one for when metagenomic data is available, and the other for when metagenomic data is not available. Both approaches are regression models for gene expression relative to abundance, enabling the estimation of fold-differences in relative gene expression across environmental gradients. Central to both models is allowing for differential detection of genomes and genes, as well as variable sampling intensity, and neither model assumes parametric distributions for expression or abundance levels (i.e., neither negative binomial-distributed observed expression levels nor normally distributed CLR-transformed genome coverages are required). In the paired samples model, we show that applying the model of Clausen et al 2026 to the ratio of expression of the target gene and the genome coverage allows us to estimate the targeted fold-difference. Because housekeeping genes are, by definition, stably expressed, their combined signal can reflect the organism’s abundance rather than gene-specific regulation. To prove this, we performed a comparison between the metagenomic relative abundance and the expression data of *Pelagomonas calceolata* (Guérin et al. 2022). Using combinations of genes, we evaluated the predictive power of its geometric mean against the metagenomic relative abundance. The patterns are evaluated for 1) specific relationships between predictive power and function and 2) relevance of the number of genes. We therefore use these housekeeping genes in the metaT only model to estimate the same fold difference in expression relative to abundance. In practice, we use the algorithms implemented in fastEmu (Teichman and Willis 2026) to test hypotheses regarding fold differences in expression relative to abundance.

### Phylogenetic tree placement

To create reference phylogenetic trees for the set of potential housekeeping genes, we began with a set of 320 orthologs from Strassert et al. (2021), which was curated to select for single-copy genes that are nearly universal in eukaryotes, with the following steps: (1) We began by removing two orthologs (tubg and rad23) which either had outparalogs with highly similar sequences in the gene set or that are so highly conserved that they would attract read mappings from outparalogs present in metatranscriptomic datasets (e.g., reads from any tubulin would map to tubg). (2) Within each ortholog, we removed sequences identified as inparalogs in their sequence identifier, sequences from organelles and prokaryotic sequences. (3) In the remaining sequences, we removed any characters not corresponding to amino acids, masked regions with non-homologous adjacent characters using PREQUAL v1.02 (-filterthresh 0.95 -removeall -noPP) (Whelan et al., 2018) and masked low-complexity regions with segmasker v1.0.0 (default arguments) (Wootton and Federhen, 1993). (4) We removed inparalogs within each ortholog that were not labeled as such in their identifier, by selecting the single longest protein sequence per species. (5) We aligned sequences within each ortholog with FSA v1.15.7 (--fast) (Bradley et al., 2009) and built hidden Markov models (HMMs) with hmmbuild v3.3 (default arguments) (Eddy, 2011). We chose FSA because it is optimized to exclude non-homologous residues from alignments, and we reasoned that the HMMs would search more effectively with this type of input. (6) We identified new sequences to be incorporated in each ortholog by searching the HMMs we built against the species present in EukProt v1 (Richter et al., 2022a) using hmmsearch v3.3 (-E 1e-10) (Eddy, 2011). EukProt v1 contains a superset of the species present in the Strassert et al. (2021) dataset. We incorporated the top hit in each new species’ proteome into a combined dataset; if the same protein sequence was identified by more than one HMM, we kept only the hit with the smallest E value. (7) We removed chimeric sequences in the combined dataset with very highly expressed genes; such sequences can occur as errors in transcriptome assemblies. Specifically, we searched all proteins with hmmsearch v3.3 (--cut_ga) using 5 Pfam domains as queries (Actin PF00022.19, HSP70 PF00012.20, HSP90 PF00183.18, Tubulin PF00091.25, ubiquitin PF00240.23) and removed those with hits below the HMM’s gathering threshold. (8) As above in step 3, we removed non-amino acid, non-homologous and low-complexity characters from the newly-added sequences. (9) We removed paralogous, misidentified or contaminant sequences from each ortholog following the procedure established in Strassert et al. (2021). We aligned each ortholog with MAFFT v7.453 (--globalpair --allowshift --unalignlevel 0.6 --maxiterate 0) (Katoh and Standley, 2013), trimmed the resulting alignments with BMGE v1.12 (-m BLOSUM75 -t AA -g 0.2 -b 5) (Criscuolo and Gribaldo, 2010), identified the most appropriate model of sequence evolution with ModelTest-NG v0.1.15 (default arguments) (Darriba et al., 2020), and reconstructed phylogenetic trees with RAxML v8.2.12 (-N 100 -f a) (Stamatakis, 2014), followed by manual examination of each resulting tree in Archaeopteryx (Han and Zmasek, 2009). To aid manual examination, we detected discrepancies between each individual gene tree and the species taxonomy from UniEuk (Berney et al., 2017) in EukProt v1, using taxtastic v0.8.9 and rppr convexify v1.1.alpha19 (Matsen et al., 2010). (10) We reconstructed new phylogenetic trees for the set of clean sequences in each ortholog using an updated procedure. We aligned with FSA as above in step 5, and used the alignment directly as input to RAxML-NG v0.7.0 (--all) (Kozlov et al., 2019) with models selected by ModelTest-NG as above in step 9. As an additional input to RAxML-NG, we created a constraint tree derived from the UniEuk taxonomy. Because the ortholog set is essentially composed of single-copy universal eukaryotic genes, their gene phylogenies should follow the species phylogeny, and any discrepancies are much more likely to be due to errors or a lack of resolution in gene tree reconstruction, rather than horizontal gene transfer or other complex evolutionary histories. Therefore, the reconstruction by RAxML-NG allowed us to estimate branch lengths and to resolve multifurcations present in the UniEuk taxonomy.

In addition to the housekeeping genes selected, we also included three genes with known or suspected regulation of expression in response to environmental cues. Flavodoxin, which responds to iron concentration, nitrate transporter (*NRT2*), modulated by nitrate concentration, and silicon transporter (*SIT*), with responses to various micronutrients. We built these trees after the housekeeping genes, and used IQ-TREE v1.6 (Nguyen et al., 2015; Minh et al., 2020), with the model automatically assigned by the algorithm and assessing the branch support with 100 standard nonparametric bootstrap replicates.

After obtaining the phylogenetic trees, we used the phyloplace v2 pipeline (Ewels et al., 2020; Barbera et al., 2019) to perform phylogenetic placements of the *Tara* Oceans Eukaryote Gene Catalog v1.5 (MATOU hereafter; Carradec et al. 2018, Pierella Karlusich et al. 2025). The alignment from each phylogenetic tree (of candidate housekeeping genes or candidate differentially regulated genes) was used to construct an HMM (Eddy, 2011) to search for orthologous sequences in the gene catalog, and afterward these sequences were placed in the phylogenetic tree with EPA-NG (Barbera et al. 2019). A placement of a sequence is represented as the likelihood weight ratio (LWR) distribution of the sequence over the whole phylogenetic tree, which can be interpreted as a confidence or probability of placing the sequence on each of the branches. Thus, each per-branch LWR ranges from 0 to 1, and they sum to 1 across all branches (i.e., total probability). A placement thus presents multiple possible locations over all the tree, from internal edges to terminal (pendant) edges. In cases where the best-matching location is clear, the LWR of that location will be high (0.9 for example), whereas when a sequence could plausibly derive from several lineages or belongs to a conserved region, the signal is spread across multiple edges, and each individual LWR is correspondingly lower (for example, 0.1).

From the placements of the assembled sequences we can include the expression and relative abundance with the metatranscriptomic and metagenomic data respectively. The mapping of MATOU was performed with BWA (version 0.7.4; Li and Durbin 2009), removing previously low-complexity reads. Reads covering at least 80% of read length with at least 95% of identity are retained, and in the case of several possible best matches, a random one was picked. For the metatranscriptomes we used raw read counts, whereas for the metagenomes only relative read abundances were available. The placement structure names ‘multiplicity’ to this type of information (Czech et al, 2022). We used gappa v0.9 (Czech et al., 2020) to modify and generate placement files during this procedure and in the subsequent analyses. Moreover, we also placed directly the reads rather than the assembled sequences to compare results. Briefly, the main differences are the usage of LAST (Frith et al. 2010) for finding the amino acid sequences that match the references, and the rest of the steps are similar. See https://github.com/beaplab/phylometatranscriptomics/tree/devel for the processing pipeline.

### Statistical analysis for phylogenetic trees

Initially, each gene was characterized over multiple statistics. We measured the number of tips in each tree, the treeness (the internal branch length divided by the total branch length), the median multiplicity, the median likelihood weight ratio of the top scoring placement and the expected distance between placement locations (EDPL; Matsen et al. 2010), divided by the median pairwise tip-to-tip distance of the reference tree over all the MATOU gene catalog.

To compare the 18S rRNA gene datasets with MATOU, and the taxonomy obtained from the phylogenetic tree, we collapsed all taxa into eight major marine protist groups: Alveolata, Stramenopiles, Rhizaria, Opisthokonta (non-metazoan), Haptista, Chloroplastida, Cryptista and Telonema. We assigned each lineage by pattern matching on its ranks, and all other eukaryotic lineages are grouped as ‘other’. To summarise all housekeeping genes in one composition per sample, we took for each fine lineage (depth 5) the median of its relative expression across the 318 genes, counting 0 in genes where the lineage is absent. These medians are summed into the major groups and rescaled to 1. The barplots described three size fractions: 0.8–5 µm, 5–20 µm, 20–180 µm and 180–2000 µm. Only samples with a profile in all four reference datasets are kept, giving 80, 54 and 110 samples (80 stations, surface and DCM). We performed the ordination of the housekeeping genes with the mean relative composition over all samples of that fraction in which the gene was detected, with absent groups counted as 0. We fitted the PCA on the Hellinger-transformed (square-root) gene × fraction compositions of the 318 housekeeping genes, with all fractions together. The reference datasets and the housekeeping median composition were transformed with the same procedure and projected on the PCA.

In parallel, to investigate relationships between gene expression, measured by read placements on a phylogenetic tree, with environmental gradients, we used the placement factorization algorithm implemented in gappa (Washburne et al., 2017; Czech and Stamatakis, 2019). Briefly, the algorithm iteratively finds edges in the tree across which the expression (metaT) or the abundance (metaG, metabarcodes) in the samples exhibit a strong relationship with a given environmental variable (the metadata). Each edge in the tree is converted into a balance between both sides (two subtrees), and these values are fit to a generalized linear model using the metadata as predictors and the balance as the predicted variable. In each iteration, the algorithm then selects the edge with the highest goodness of fit, which determines the subtree exhibiting the strongest response to the environmental data. Given that our specific case is focused on differentiating between the regulation of expression and changes in relative abundance, there is the need to add another step. For each sample, we obtain the ratio between metatranscriptomic read counts and the metagenomic reads per million (converted back to counts removing the scaling). These ratios are afterward the input for the placement factorization algorithm. The resulting factors identify clades whose transcript-to-abundance-proxy ratios vary along the environmental gradient. Such variation is consistent with changes in expression relative to the chosen proxy, but remains sensitive to its accuracy. Moreover, to evaluate the feasibility of the median housekeeping genes as an abundance proxy, we compared the direction and strength of fold change between both metagenomic and median housekeeping genes using the same procedure.

The factorization algorithm always produces a result, since it is simply maximizing the goodness of fit in each iteration. Therefore, we also perform a Wilcoxon rank-sum test to assess significance, and we calculate the fold change between conditions. Finally, we visualized directly the contrasts of the multiple factors, since the iterative nature of the placement factorization can make that finding of inner factors from outer bigger ones change the initial factor importance. To evaluate the feasibility of the median housekeeping genes as an abundance proxy, we compared the direction and strength of fold change between both methods using the same procedure.

## Data availability and reproducibility

All the code, package version and parameters are available in the following repository: https://github.com/beaplab/inferring-robust-gene-expression. The phylogenetic trees, expression, and abundance tables are all compiled and referenced in https://zenodo.org/records/24682795.

A step-by-step example workflow for the taxon-centric analysis and for the gene-centric analysis can be found in https://github.com/beaplab/inferring-robust-gene-expression/tree/main/workflows.

## Acknowledgments

We want to thank Pierre Barbera and Fabien Burki for discussions and contributions early in this project, Quentin Carradec for graciously lending multiple omic datasets, and Daniel Lundin for contributing ideas and help with Nextflow and PhyloPlace. Moreover, we would like to thank Eduard Ocaña-Pallarès and Miguel M. Sandín for numerous discussions.

## AI usage statement

This work used Claude Code for the following steps:

- Generating visualizations of the data, with review afterwards of the steps.
- To perform code refactoring of the overall repository. Each piece has been reviewed afterwards.
- To discuss the results.
- For grammatical correction of the text.

## References

1. Alexander H, Hu SK, Krinos AI, Pachiadaki M, Tully BJ, Neely CJ, Reiter T. 2023. Eukaryotic genomes from a global metagenomic data set illuminate trophic modes and biogeography of ocean plankton. mBio 14:e01676–23. DOI: 10.1128/mbio.01676-23

2. Arif S, MacNeil MA. 2022. Applying the structural causal model framework for observational causal inference in ecology. Ecological Monographs 93:e1554. DOI: 10.1002/ecm.1554

3. Arumugam M. 2023. msamtools. GitHub. https://github.com/arumugamlab/msamtools

4. Barbera P, Kozlov AM, Czech L, Morel B, Darriba D, Flouri T, Stamatakis A. 2019. EPA-ng: massively parallel evolutionary placement of genetic sequences. Systematic Biology 68:365–369. DOI: 10.1093/sysbio/syy054

5. Berney C, Ciuprina A, Bender S, Brodie J, Edgcomb V, Kim E, Rajan J, Parfrey LW, Adl S, Audic S, Bass D, Caron DA, Cochrane G, Czech L, Dunthorn M, Geisen S, Glöckner FO, Mahé F, Quast C, Kaye JZ, Simpson AGB, Stamatakis A, del Campo J, Yilmaz P, de Vargas C. 2017. UniEuk: time to speak a common language in protistology! Journal of Eukaryotic Microbiology 64:407–411. DOI: 10.1111/jeu.12414

6. Bradley RK, Roberts A, Smoot M, Juvekar S, Do J, Dewey C, Holmes I, Pachter L. 2009. Fast statistical alignment. PLOS Computational Biology 5:e1000392. DOI: 10.1371/journal.pcbi.1000392

7. Brown CT, Irber L. 2016. sourmash: a library for MinHash sketching of DNA. Journal of Open Source Software 1:27. DOI: 10.21105/joss.00027

8. Busseni G, Rocha Jimenez Vieira F, Amato A, Pelletier E, Pierella Karlusich JJ, Ferrante MI, Wincker P, Rogato A, Bowler C, Sanges R, Maiorano L, Chiurazzi M, Ribera d’Alcalà M, Caputi L, Iudicone D. 2019. Meta-omics reveals genetic flexibility of diatom nitrogen transporters in response to environmental changes. Molecular Biology and Evolution 36:2522–2535. DOI: 10.1093/molbev/msz157

9. Cantalapiedra CP, Hernández-Plaza A, Letunic I, Bork P, Huerta-Cepas J. 2021. eggNOG-mapper v2: functional annotation, orthology assignments, and domain prediction at the metagenomic scale. Molecular Biology and Evolution 38:5825–5829. DOI: 10.1093/molbev/msab293

10. Carradec Q, Pelletier E, Da Silva C, Alberti A, Seeleuthner Y, Blanc-Mathieu R, Lima-Mendez G, Rocha F, Tirichine L, Labadie K, Kirilovsky A, Bertrand A, Engelen S, Madoui MA, Méheust R, Poulain J, Romac S, Richter DJ, Yoshikawa G, Dimier C, Kandels-Lewis S, Picheral M, Searson S, Tara Oceans Coordinators, Jaillon O, Aury JM, Karsenti E, Sullivan MB, Sunagawa S, Bork P, Not F, Hingamp P, Raes J, Guidi L, Ogata H, de Vargas C, Iudicone D, Bowler C, Wincker P. 2018. A global ocean atlas of eukaryotic genes. Nature Communications 9:373. DOI: 10.1038/s41467-017-02342-1

11. Clausen DS, Teichman SV, Willis AD. 2026. Estimating ratios of means of multicategory data observed with sample and category perturbations. Biometrika 113:asag009. DOI: 10.1093/biomet/asag009

12. Cohen NR, Krinos AI, Kell RM, Chmiel RJ, Moran DM, McIlvin MR, Lopez PZ, Barth AJ, Stone JP, Alanis BA, Chan EW, Breier JA, Jakuba MV, Johnson R, Alexander H, Saito MA. 2024. Microeukaryote metabolism across the western North Atlantic Ocean revealed through autonomous underwater profiling. Nature Communications 15:7325. DOI: 10.1038/s41467-024-51583-4

13. Criscuolo A, Gribaldo S. 2010. BMGE (Block Mapping and Gathering with Entropy): a new software for selection of phylogenetic informative regions from multiple sequence alignments. BMC Evolutionary Biology 10:210. DOI: 10.1186/1471-2148-10-210

14. Czech L, Stamatakis A. 2019. Scalable methods for analyzing and visualizing phylogenetic placement of metagenomic samples. PLOS ONE 14:e0217050. DOI: 10.1371/journal.pone.0217050

15. Czech L, Barbera P, Stamatakis A. 2020. Genesis and Gappa: processing, analyzing and visualizing phylogenetic (placement) data. Bioinformatics 36:3263–3265. DOI: 10.1093/bioinformatics/btaa070

16. Czech L, Stamatakis A, Dunthorn M, Barbera P. 2022. Metagenomic analysis using phylogenetic placement—a review of the first decade. Frontiers in Bioinformatics 2:871393. DOI: 10.3389/fbinf.2022.871393

17. Darriba D, Posada D, Kozlov AM, Stamatakis A, Morel B, Flouri T. 2020. ModelTest-NG: a new and scalable tool for the selection of DNA and protein evolutionary models. Molecular Biology and Evolution 37:291–294. DOI: 10.1093/molbev/msz189

18. Delmont TO, Eren AM. 2018. Linking pangenomes and metagenomes: the Prochlorococcus metapangenome. PeerJ 6:e4320. DOI: 10.7717/peerj.4320

19. Delmont TO, Gaia M, Hinsinger DD, Frémont P, Vanni C, Fernandez-Guerra A, Eren AM, Kourlaiev A, d’Agata L, Clayssen Q, Villar E, Labadie K, Cruaud C, Poulain J, Da Silva C, Wessner M, Noel B, Aury JM, Tara Oceans Coordinators, de Vargas C, Bowler C, Karsenti E, Pelletier E, Wincker P, Jaillon O. 2022. Functional repertoire convergence of distantly related eukaryotic plankton lineages abundant in the sunlit ocean. Cell Genomics 2:100123. DOI: 10.1016/j.xgen.2022.100123

20. Di Tommaso P, Chatzou M, Floden EW, Barja PP, Palumbo E, Notredame C. 2017. Nextflow enables reproducible computational workflows. Nature Biotechnology 35:316–319. DOI: 10.1038/nbt.3820

21. Duchêne C, Bouly JP, Pierella Karlusich Karlusich JJ, Vernay E, Sellés J, Bailleul B, Bowler C, Ribera d’Alcalà M, Falciatore A, Jaubert M. 2024. Diatom phytochromes integrate the underwater light spectrum to sense depth. Nature 637:691–697. DOI: 10.1038/s41586-024-08301-3

22. Eddy SR. 2011. Accelerated profile HMM searches. PLOS Computational Biology 7:e1002195. DOI: 10.1371/journal.pcbi.1002195

23. Edwards KF, Li Q, McBeain KA, Schvarcz CR, Steward GF. 2023. Trophic strategies explain the ocean niches of small eukaryotic phytoplankton. Proceedings of the Royal Society B: Biological Sciences 290:20222021. DOI: 10.1098/rspb.2022.2021

24. Evans C, Hardin J, Stoebel DM. 2018. Selecting between-sample RNA-Seq normalization methods from the perspective of their assumptions. Briefings in Bioinformatics 19:776–792. DOI: 10.1093/bib/bbx008

25. Evans JT, Denef VJ. 2020. To dereplicate or not to dereplicate? mSphere 5:e00971–19. DOI: 10.1128/msphere.00971-19

26. Ewels PA, Peltzer A, Fillinger S, Patel H, Alneberg J, Wilm A, Garcia MU, Di Tommaso P, Nahnsen S. 2020. The nf-core framework for community-curated bioinformatics pipelines. Nature Biotechnology 38:276–278. DOI: 10.1038/s41587-020-0439-x

27. Frith MC, Wan R, Horton P. 2010. Incorporating sequence quality data into alignment improves DNA read mapping. Nucleic Acids Research 38:e100. DOI: 10.1093/nar/gkq010

28. Furusawa C, Kaneko K. 2003. Zipf’s law in gene expression. Physical Review Letters 90:088102. DOI: 10.1103/PhysRevLett.90.088102

29. Graff van Creveld S, Coesel SN, Blaskowski S, Groussman RD, Schatz MJ, Armbrust EV. 2023. Divergent functions of two clades of flavodoxin in diatoms mitigate oxidative stress and iron limitation. eLife 12:e84392. DOI: 10.7554/eLife.84392

30. Guérin N, Ciccarella M, Flamant E, Frémont P, Mangenot S, Istace B, Noel B, Belser C, Bertrand L, Labadie K, Cruaud C, Romac S, Bachy C, Gachenot M, Pelletier E, Alberti A, Jaillon O, Wincker P, Aury JM, Carradec Q. 2022. Genomic adaptation of the picoeukaryote Pelagomonas calceolata to iron-poor oceans revealed by a chromosome-scale genome sequence. Communications Biology 5:983. DOI: 10.1038/s42003-022-03939-z

31. Guérin N, Seyman C, Orvain C, Bertrand L, Gourvil P, Probert I, Vacherie B, Brun É, Magdelenat G, Labadie K, Wincker P, Thurotte A, Carradec Q. 2025. Transcriptomic response of the picoalga Pelagomonas calceolata to nitrogen availability: new insights into cyanate lyase function. Microbiology Spectrum 13:e02654–24. DOI: 10.1128/spectrum.02654-24

32. Han MV, Zmasek CM. 2009. phyloXML: XML for evolutionary biology and comparative genomics. BMC Bioinformatics 10:356. DOI: 10.1186/1471-2105-10-356

33. Jamy M, Ramond P, Bass D, del Campo J, Dunthorn M, Lara E, Mitra A, Vaulot D, Santoferrara L. 2026. Towards a trait-based framework for protist ecology and evolution. Trends in Microbiology 34:242–251. DOI: 10.1016/j.tim.2025.08.008

34. Joshi CJ, Ke W, Drangowska-Way A, O’Rourke EJ, Lewis NE. 2022. What are housekeeping genes? PLOS Computational Biology 18:e1010295. DOI: 10.1371/journal.pcbi.1010295

35. Karsenti E, Acinas SG, Bork P, Bowler C, De Vargas C, Raes J, Sullivan M, Arendt D, Benzoni F, Claverie JM, Follows M, Gorsky G, Hingamp P, Iudicone D, Jaillon O, Kandels-Lewis S, Krzic U, Not F, Ogata H, Pesant S, Reynaud EG, Sardet C, Sieracki ME, Speich S, Velayoudon D, Weissenbach J, Wincker P, Tara Oceans Consortium. 2011. A holistic approach to marine eco-systems biology. PLOS Biology 9:e1001177. DOI: 10.1371/journal.pbio.1001177

36. Katoh K, Standley DM. 2013. MAFFT multiple sequence alignment software version 7: improvements in performance and usability. Molecular Biology and Evolution 30:772–780. DOI: 10.1093/molbev/mst010

37. Keeling PJ, del Campo J. 2017. Marine protists are not just big bacteria. Current Biology 27:R541–R549. DOI: 10.1016/j.cub.2017.03.075

38. Kozlov AM, Darriba D, Flouri T, Morel B, Stamatakis A. 2019. RAxML-NG: a fast, scalable and user-friendly tool for maximum likelihood phylogenetic inference. Bioinformatics 35:4453–4455. DOI: 10.1093/bioinformatics/btz305

39. Krinos AI, Brisbin MM, Hu SK, Cohen NR, Rynearson TA, Follows MJ, Schulz F, Alexander H. 2024. Missing microbial eukaryotes and misleading meta-omic conclusions. Nature Communications 15:9873. DOI: 10.1038/s41467-024-52212-w

40. Li H, Durbin R. 2009. Fast and accurate short read alignment with Burrows–Wheeler transform. Bioinformatics 25:1754–1760. DOI: 10.1093/bioinformatics/btp324

41. Li Q, Edwards KF, Schvarcz CR, Selph KE, Steward GF. 2020. Plasticity in the grazing ecophysiology of Florenciella (Dichtyochophyceae), a mixotrophic nanoflagellate that consumes Prochlorococcus and other bacteria. Limnology and Oceanography 66:47–60. DOI: 10.1002/lno.11585

42. López-Escardó D, Obiol A, Marimon G, López-Alforja X, Vaqué D, Forn I, Logares R, Yau S, Fornas Ò, Martínez-García M, Massana R. 2026. Single-cell genomics reveals genome streamlining and functional traits in dominant uncultured marine protists. PNAS 123:e2621594123. DOI: 10.1073/pnas.2621594123

43. Love MI, Huber W, Anders S. 2014. Moderated estimation of fold change and dispersion for RNA-seq data with DESeq2. Genome Biology 15:550. DOI: 10.1186/s13059-014-0550-8

44. Mäki A, Salmi P, Mikkonen A, Kremp A, Tiirola M. 2017. Sample preservation, DNA or RNA extraction and data analysis for high-throughput phytoplankton community sequencing. Frontiers in Microbiology 8:1848. DOI: 10.3389/fmicb.2017.01848

45. Maniscalco MA, Brzezinski MA, Lampe RH, Cohen NR, McNair HM, Ellis KA, Brown M, Till CP, Twining BS, Bruland KW, Marchetti A, Thamatrakoln K. 2022. Diminished carbon and nitrate assimilation drive changes in diatom elemental stoichiometry independent of silicification in an iron-limited assemblage. ISME Communications 2:57. DOI: 10.1038/s43705-022-00136-1

46. Marron AO, Ratcliffe S, Wheeler GL, Goldstein RE, King N, Not F, de Vargas C, Richter DJ. 2016. The evolution of silicon transport in eukaryotes. Molecular Biology and Evolution 33:3226–3248. DOI: 10.1093/molbev/msw209

47. Matsen FA, Kodner RB, Armbrust EV. 2010. pplacer: linear time maximum-likelihood and Bayesian phylogenetic placement of sequences onto a fixed reference tree. BMC Bioinformatics 11:538. DOI: 10.1186/1471-2105-11-538

48. McLaren MR, Willis AD, Callahan BJ. 2019. Consistent and correctable bias in metagenomic sequencing experiments. eLife 8:e46923. DOI: 10.7554/eLife.46923

49. Minh BQ, Schmidt HA, Chernomor O, Schrempf D, Woodhams MD, von Haeseler A, Lanfear R. 2020. IQ-TREE 2: new models and efficient methods for phylogenetic inference in the genomic era. Molecular Biology and Evolution 37:1530–1534. DOI: 10.1093/molbev/msaa015

50. Nguyen LT, Schmidt HA, von Haeseler A, Minh BQ. 2015. IQ-TREE: a fast and effective stochastic algorithm for estimating maximum-likelihood phylogenies. Molecular Biology and Evolution 32:268–274. DOI: 10.1093/molbev/msu300

51. Patro R, Duggal G, Love MI, Irizarry RA, Kingsford C. 2017. Salmon provides fast and bias-aware quantification of transcript expression. Nature Methods 14:417–419. DOI: 10.1038/nmeth.4197

52. Perneel M, Alexander H, Hablützel PI, Maere S. 2025. A case for absolute gene expression estimates in microbiome studies using metatranscriptomics. The ISME Journal 19:wraf188. DOI: 10.1093/ismejo/wraf188

53. Pierella Karlusich Karlusich JJ, Cosnier K, Zinger L, Henry N, Nef C, Bernard G, Scalco E, Dvorak E, Tara Oceans Coordinators, Rocha Jimenez Vieira F, Delage E, Chaffron S, Ovchinnikov S, Zingone A, Bowler C. 2025. Patterns and drivers of diatom diversity and abundance in the global ocean. Nature Communications 16:3452. DOI: 10.1038/s41467-025-58027-7

54. Régimbeau A, Aumont O, Bowler C, Guidi L, Jackson GA, Karsenti E, Memery L, Tagliabue A, Eveillard D. 2025. Unveiling the link between phytoplankton molecular physiology and biogeochemical cycling via genome-scale modeling. Science Advances 11:eadq3593. DOI: 10.1126/sciadv.adq3593

55. Richter DJ, Berney C, Strassert JFH, Poh YP, Herman EK, Muñoz-Gómez SA, Wideman JG, Burki F, de Vargas C. 2022a. EukProt: a database of genome-scale predicted proteins across the diversity of eukaryotes. Peer Community Journal 2:e56. DOI: 10.24072/pcjournal.173

56. Richter DJ, Watteaux R, Vannier T, Leconte J, Frémont P, Reygondeau G, Maillet N, Henry N, Benoit G, Da Silva O, Delmont TO, Fernàndez-Guerra A, Suweis S, Narci R, Berney C, Eveillard D, Gavory F, Guidi L, Labadie K, Mahieu E, Poulain J, Romac S, Roux S, Dimier C, Kandels S, Picheral M, Searson S, Tara Oceans Coordinators, Pesant S, Aury J-M, Brum JR, Lemaitre C, Pelletier E, Bork P, Sunagawa S, Lombard F, Karp-Boss L, Bowler C, Sullivan MB, Karsenti E, Mariadassou M, Probert I, Peterlongo P, Wincker P, de Vargas C, Ribera d’Alcalà M, Iudicone D, Jaillon O. 2022b. Genomic evidence for global ocean plankton biogeography shaped by large-scale current systems. eLife 11:e78129. DOI: 10.7554/eLife.78129

57. Risso D, Ngai J, Speed TP, Dudoit S. 2014. Normalization of RNA-seq data using factor analysis of control genes or samples. Nature Biotechnology 32:896–902. DOI: 10.1038/nbt.2931

58. Salazar G, Paoli L, Alberti A, Huerta-Cepas J, Ruscheweyh HJ, Cuenca M, Field CM, Coelho LP, Cruaud C, Engelen S, Gregory AC, Labadie K, Marec C, Pelletier E, Royo-Llonch M, Roux S, Sánchez P, Uehara H, Zayed AA, Zeller G, Carmichael M, Dimier C, Ferland J, Kandels S, Picheral M, Pisarev S, Poulain J, Tara Oceans Coordinators, Sunagawa S. 2019. Gene expression changes and community turnover differentially shape the global ocean metatranscriptome. Cell 179:1068–1083. DOI: 10.1016/j.cell.2019.10.014

59. Schoenle A, Francis O, Archibald JM, Burki F, de Vries J, Dumack K, Eme L, Florent I, Hehenberger E, Hoffmeyer TT, Irisarri I, Lara E, Leger MM, Lukeš J, Massana R, Mathur V, Nitsche F, Strassert JFH, Worden AZ, Yurchenko V, del Campo J, Waldvogel AM. 2025. Protist genomics: key to understanding eukaryotic evolution. Trends in Genetics 41:868–882. DOI: 10.1016/j.tig.2025.05.004

60. Stamatakis A. 2014. RAxML version 8: a tool for phylogenetic analysis and post-analysis of large phylogenies. Bioinformatics 30:1312–1313. DOI: 10.1093/bioinformatics/btu033

61. Strassert JFH, Irisarri I, Williams TA, Burki F. 2021. A molecular timescale for eukaryote evolution with implications for the origin of red algal-derived plastids. Nature Communications 12:1879. DOI: 10.1038/s41467-021-22044-z

62. Sunagawa S, Acinas SG, Bork P, Bowler C, Tara Oceans Coordinators, Eveillard D, Gorsky G, Guidi L, Iudicone D, Karsenti E, Lombard F, Ogata H, Pesant S, Sullivan MB, Wincker P, de Vargas C. 2020. *Tara* Oceans: towards global ocean ecosystems biology. Nature Reviews Microbiology 18:428–445. DOI: 10.1038/s41579-020-0364-5

63. Teichman S, Willis AD. 2026. Scalable fold-change estimation from microbial metagenomics. bioRxiv. DOI: 10.64898/2026.10.08.757531

64. Vasimuddin M, Misra S, Li H, Aluru S. 2019. Efficient architecture-aware acceleration of BWA-MEM for multicore systems. 2019 IEEE International Parallel and Distributed Processing Symposium (IPDPS) 314–324. DOI: 10.1109/IPDPS.2019.00041

65. Washburne AD, Silverman JD, Leff JW, Bennett DJ, Darcy JL, Mukherjee S, Fierer N, David LA. 2017. Phylogenetic factorization of compositional data yields lineage-level associations in microbiome datasets. PeerJ 5:e2969. DOI: 10.7717/peerj.2969

66. Whelan S, Irisarri I, Burki F. 2018. PREQUAL: detecting non-homologous characters in sets of unaligned homologous sequences. Bioinformatics 34:3929–3930. DOI: 10.1093/bioinformatics/bty448

67. Wootton JC, Federhen S. 1993. Statistics of local complexity in amino acid sequences and sequence databases. Computers & Chemistry 17:149–163. DOI: 10.1016/0097-8485(93)85006-X

68. Zhao C, Shi ZJ, Pollard KS. 2023. Pitfalls of genotyping microbial communities with rapidly growing genome collections. Cell Systems 14:160–176. DOI: 10.1016/j.cels.2022.12.007

