## Supplementary Info 1 for "Inferring robust gene expression variation in eukaryotic metatranscriptomes"

### 1 Estimating fold-changes in expression when accounting for abundance

Let $\mu_{ijk}$ denote the true gene expression of gene $k$ by genome $j$ in sample $i$, that is, the number of gene transcripts in the environment (e.g., measured in mRNA transcripts per unit volume). Let $\alpha_{ij}$ denote the true abundance of genome $j$ in sample $i$, that is, the number of genome (or cell) copies in the environment. Neither of these quantities is observed or known directly. However, if they were known, along with environmental covariate information $X_i = (X_{i1}, \ldots, X_{ip})^T$, we would like to estimate $(\beta_{jk1}, \beta_{jk2}, \ldots, \beta_{jkp})$ in the following model:

$$\log\left(\left[\frac{\mathbb{E}[\mu_{ijk}]}{\mathbb{E}[\alpha_{ij}]}\right]\right) = \beta_{jk0} + X_i^T \beta_{jk}, \tag{1}$$

or equivalently,

$$\mathbb{E}[\mu_{ijk}] = \mathbb{E}[\alpha_{ij}] \times e^{\beta_{jk0}} \times e^{\beta_{jk1} X_{i1}} \times \ldots \times e^{\beta_{jkp} X_{ip}}, \tag{2}$$

where $\mathbb{E}[Z]$ denotes the average, or expected value, of a random variable $Z$. In this model, $e^{\beta_{jkq}}$ is the fold-difference in the average abundance of genome $j$'s expression of gene $k$ when comparing across samples in which genome $j$ has the same average abundance *and* that are similar with respect to $X_{i1}, \ldots, X_{i,q-1}, X_{i,q+1}, \ldots X_{ip}$, but differ in $X_{iq}$ by one unit. Therefore, we broadly refer to these parameters as “differences in expression per unit abundance”.

It would be straightforward to estimate $\beta_{jk}$ if $\mu_{ijk}$ and $\alpha_{ij}$ were known. However, we only observe

- $W_{ijk}$, the observed number of copies of transcripts of gene $k$ by genome $j$ in sample $i$ (i.e., metatranscriptomic read count). This quantity is not the same as $\mu_{ijk}$; and
- $Y_{ij}$, the observed coverage of genome $j$ in sample $i$. This quantity is not the same as $\alpha_{ij}$.

We therefore need assumptions to link $W_{ijk}$ to $\mu_{ijk}$, and $Y_{ij}$ to $\alpha_{ij}$. We select the following assumptions:

$$\mathbb{E}Y_{ij} = e^{z_i} \times e^{\delta_j} \times \mathbb{E}\alpha_{ij} \tag{3}$$

$$\mathbb{E}W_{ijk} = e^{z_i^*} \times e^{\delta_{jk}} \times \mathbb{E}\mu_{ijk} \tag{4}$$

$$\beta_{jhq} = 0 \quad \text{for all housekeeping genes } h \text{ and covariates } q \tag{5}$$

That is,

- that different samples are sequenced unequally intensely ($z_i$ is not necessarily equal to $z_{i'}$)
- that different genomes are detected unequally well ($\delta_j$ is not necessarily equal to $\delta_{j'}$)
- for two genomes of comparable detectability in the same sample, the ratio of the expected genome coverages reflects the ratio of the expected genome abundances
- that different genes are detected unequally well ($\delta_{jk}$ is not necessarily equal to $\delta_{jk'}$)
- for two genes of comparable detectability originating in the same organism and in the same sample, the ratio of the genes’ abundance reflects the ratio of their observed expression
- the expression of housekeeping genes does not differ across environmental gradients, except through the abundance of the genome

The above assumptions generalize the genome-specific biases described and validated by McLaren et al (2019) to both genes and genomes.

Under these assumptions,

$$\log\left(\frac{\mathbb{E}W_{ijk}}{\mathbb{E}Y_{ij}}\right) = X_i^T\beta_{jk} + \delta_{jk} - \delta_j + z_i^* - z_i. \tag{6}$$

One advantage of this model and these assumptions is that it is not necessary to adjust the expression data $W_{ijk}$ nor abundance data $Y_{ij}$ by any “normalization,” including gene length. The number of reads recruited and coverage could be used interchangably, because the discrepancy is incorporated into $\delta_{jk}$.

Model (6) is closely related to the model studied by Clausen et al (2026) and a method to estimate $\beta_{jk}$ is implemented in the software package `radEmu`. The outcome data should be the ratio $\frac{W_{ijk}}{Y_{ij}}$, and the identifiability function should be $g = \frac{1}{|\mathcal{H}|}\sum_{h \in \mathcal{H}} \beta_{jhq}$ for $\mathcal{H}$ a set of housekeeping genes. Under these assumptions, $\beta_{jkq}$ can be interpreted as described above, that is, as the log fold-difference in the average abundance of genome $j$’s expression per unit abundance of gene $k$ when comparing across samples that are similar with respect to $X_{i1}, \ldots, X_{i,q-1}, X_{i,q+1}, \ldots X_{ip}$, but differ in $X_{iq}$ by one unit:

$$e^{\beta_{jkq}} = \frac{\dfrac{\mathbb{E}\left[\mu_{ijk} \mid X_{i1} = x_1, \ldots, X_{i,q-1} = x_{q-1}, X_{i,q} = x_q + 1, X_{i,q+1} = x_{q+1}, \ldots, X_{ip} = x_p\right]}{\mathbb{E}\left[\alpha_{ij} \mid X_{i1} = x_1, \ldots, X_{i,q-1} = x_{q-1}, X_{i,q} = x_q + 1, X_{i,q+1} = x_{q+1}, \ldots, X_{ip} = x_p\right]}}{\dfrac{\mathbb{E}\left[\mu_{ijk} \mid X_{i1} = x_1, \ldots, X_{i,q-1} = x_{q-1}, X_{i,q} = x_q, X_{i,q+1} = x_{q+1}, \ldots, X_{ip} = x_p\right]}{\mathbb{E}\left[\alpha_{ij} \mid X_{i1} = x_1, \ldots, X_{i,q-1} = x_{q-1}, X_{i,q} = x_q, X_{i,q+1} = x_{q+1}, \ldots, X_{ip} = x_p\right]}}.$$

### 2 Estimating fold-changes in expression without accounting for abundance

In the absence of metagenomic data $Y_{ij}$, we can estimate the fold-difference in the expression of gene $k$ by genome $j$ across levels of $X_i$. Note that fold-differences in expression is a *different* quantity from fold-differences in expression per unit genome abundance. Specifically, we can estimate $\gamma_{jk}$ in the model

$$\log\left(\mathbb{E}[\mu_{ijk}]\right) = X_i^T\gamma_{jk} \tag{7}$$

under the assumptions that

$$\mathbb{E}W_{ijk} = e^{z_i} \times e^{\delta_{jk}} \times \mathbb{E}\mu_{ijk} \tag{8}$$

$$\log\left(\mathbb{E}[\alpha_{ij}]\right) = X_i^T\lambda_j \tag{9}$$

$$\gamma_{jhq} = \lambda_{jq} \quad \text{for all housekeeping genes } h \text{ and covariates } q \tag{10}$$

Assumption (10) reflects that the fold-difference in the expression of housekeeping genes is equal to the fold-difference in the genome abundance.

With these assumptions, this model is a straightforward application of `radEmu` to metatranscriptome data, where gene expression data (for a given genome) are used as the outcome data and the identifiability constraint is $g = \frac{1}{|\mathcal{H}|}\sum_{h \in \mathcal{H}} \gamma_{jhq}$. Under these assumptions, $\gamma_{jkq}$ has the same interpretation as $\beta_{jkq}$, that is, as the log fold-difference in the average abundance of genome $j$’s expression per unit abundance of gene $k$ when comparing across samples that are similar with respect to $X_{i1}, \ldots, X_{i,q-1}, X_{i,q+1}, \ldots X_{ip}$, but differ in $X_{iq}$ by one unit:

$$e^{\gamma_{jkq}} = \frac{\dfrac{\mathbb{E}\left[\mu_{ijk} \mid X_{i1} = x_1, \ldots, X_{i,q-1} = x_{q-1}, X_{i,q} = x_q + 1, X_{i,q+1} = x_{q+1}, \ldots, X_{ip} = x_p\right]}{\mathbb{E}\left[\alpha_{ij} \mid X_{i1} = x_1, \ldots, X_{i,q-1} = x_{q-1}, X_{i,q} = x_q + 1, X_{i,q+1} = x_{q+1}, \ldots, X_{ip} = x_p\right]}}{\dfrac{\mathbb{E}\left[\mu_{ijk} \mid X_{i1} = x_1, \ldots, X_{i,q-1} = x_{q-1}, X_{i,q} = x_q, X_{i,q+1} = x_{q+1}, \ldots, X_{ip} = x_p\right]}{\mathbb{E}\left[\alpha_{ij} \mid X_{i1} = x_1, \ldots, X_{i,q-1} = x_{q-1}, X_{i,q} = x_q, X_{i,q+1} = x_{q+1}, \ldots, X_{ip} = x_p\right]}}.$$

### 3 Algorithms for Estimation and Testing

As the number of genes $k$ that is typically considered in a metatranscriptomic analysis is large, we use the computationally efficient approximation of `radEmu`, `fastEmu` (Teichman & Willis 2026), to test hypotheses about the parameters discussed above.
