## Supplementary Figures for "Inferring robust gene expression variation in eukaryotic metatranscriptomes"

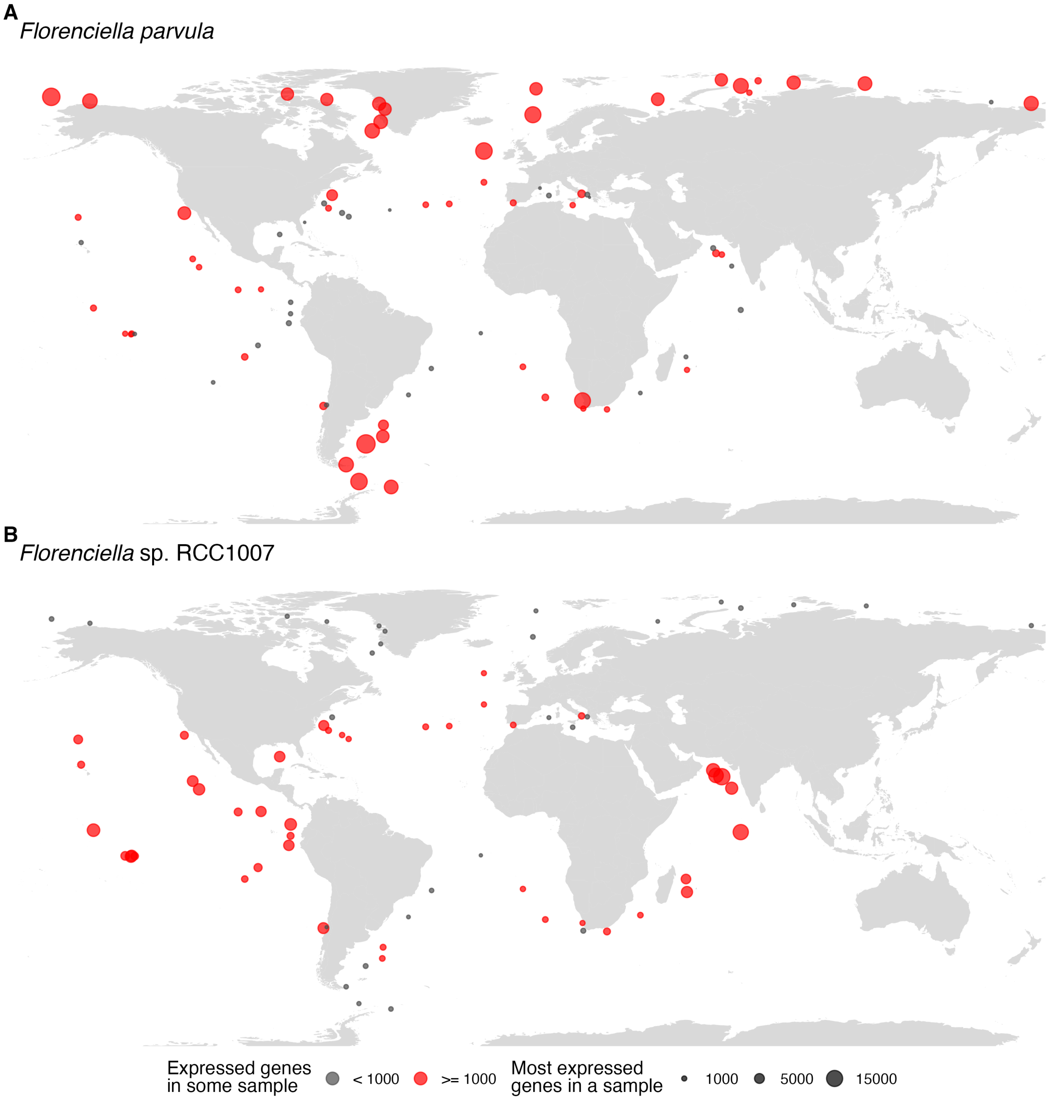


**Supplementary Figure S1.** Tara stations where (A) *Florenciella parvula* and (B) *Florenciella* sp. RCC1007 are expressed (companion of Fig. 3E–F). Point size: the highest number of genes of the species expressed (TPM > 0) in any sample of the station; same scale in both panels. Red: stations with at least one sample with ≥ 1000 expressed genes.

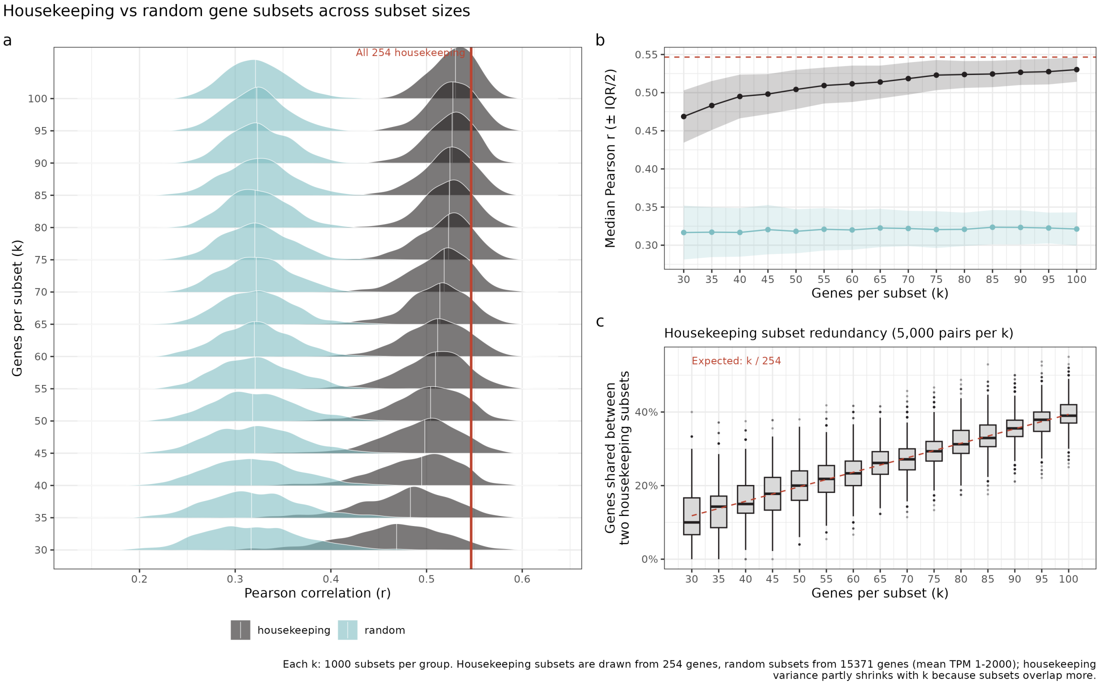



**Supplementary Figure S2.** Housekeeping vs random gene subsets across subset sizes in *Pelagomonas calceolata*. (a) Distributions of the Pearson correlation (r) between metagenomic abundance and the geometric mean of expression for 1,000 subsets per size k (30–100 genes), drawn from the 254 housekeeping genes (grey) or from 15,371 expressed genes (mean TPM 1–2000; blue). The red line marks all 254 housekeeping genes. (b) Median r (± IQR/2) per k: housekeeping subsets improve with k (0.47 at k = 30, 0.53 at k = 100) and approach the full set (0.55), while random subsets stay at ~0.32. (c) Fraction of genes shared between two housekeeping subsets (5,000 pairs per k), with the expectation k/254. Part of the narrowing of housekeeping distributions with k comes from this overlap.

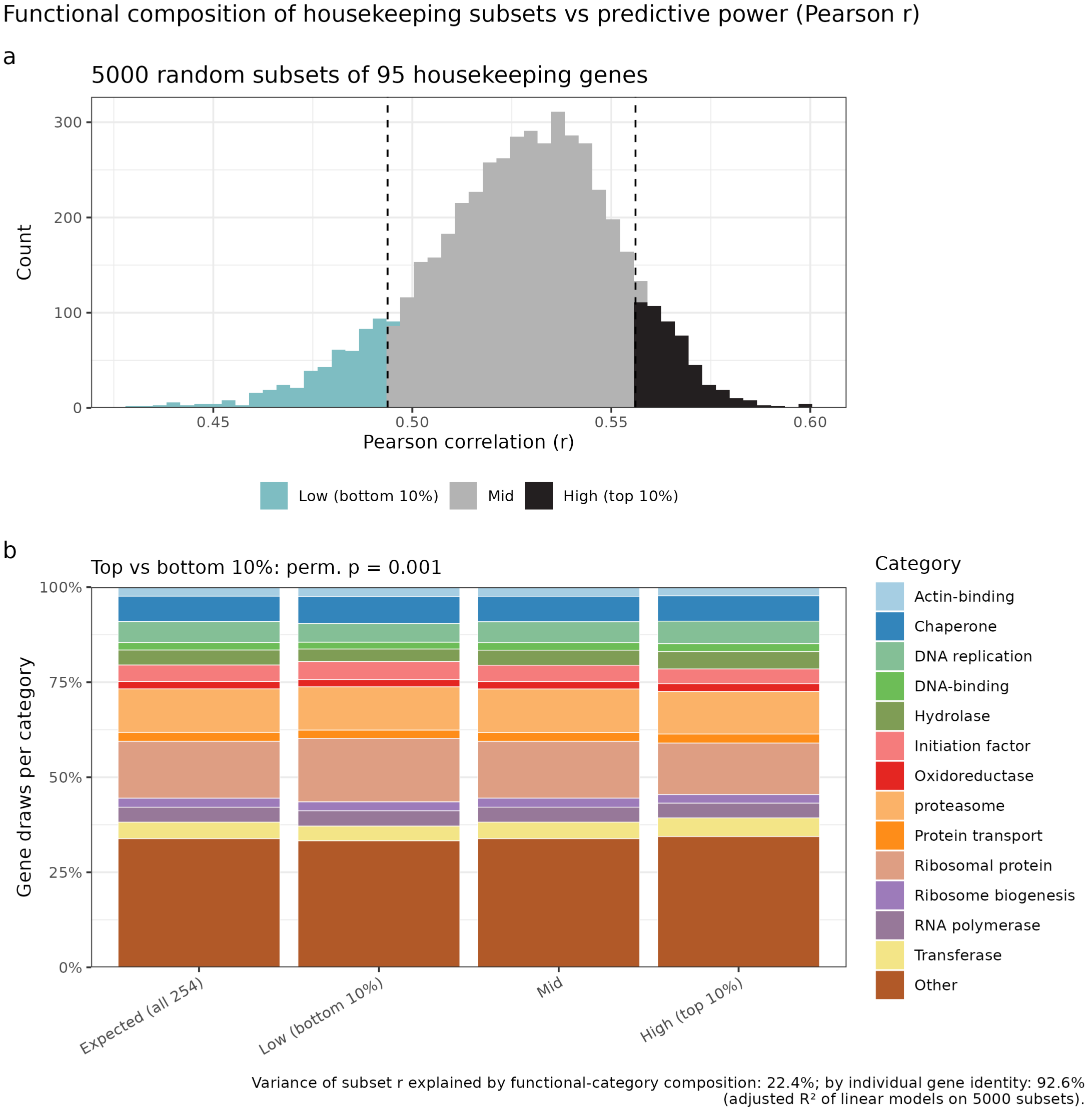



**Supplementary Figure S3.** Functional composition of housekeeping gene subsets and their predictive power in *Pelagomonas calceolata*. (a) Distribution of the Pearson correlation (r) between metagenomic abundance and the geometric mean of expression for 5,000 random subsets of 95 housekeeping genes; dashed lines mark the bottom and top 10%. (b) Functional-category composition of the genes drawn in the low, mid and high r subsets, compared with the expected composition of all 254 housekeeping genes.

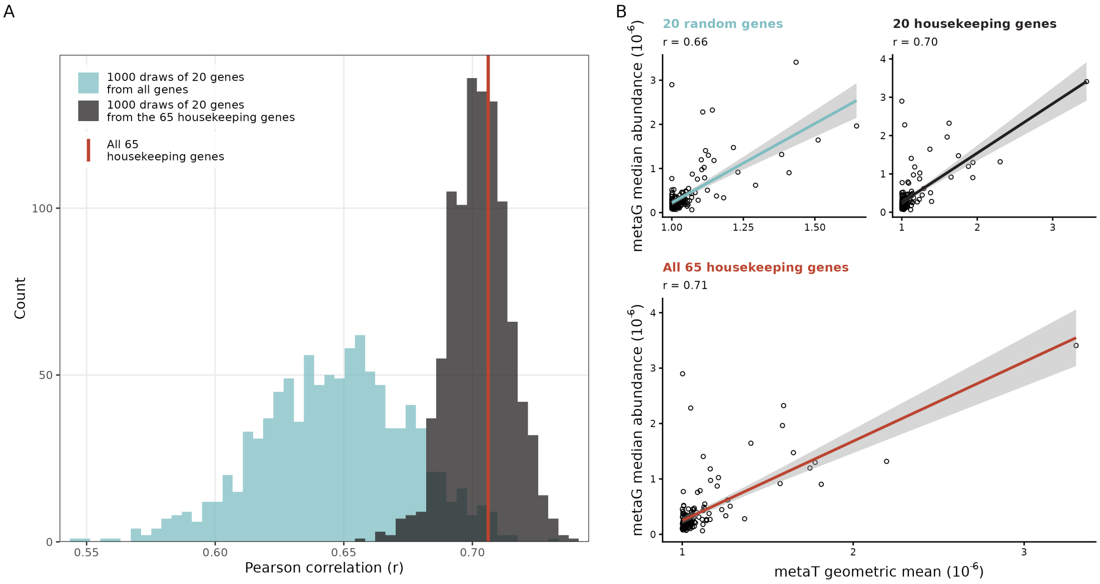


**Supplementary Figure S4.** Housekeeping genes as an abundance proxy in *Bathycoccus prasinos*. (A) Pearson correlation (r) between the metagenomic abundance of *B. prasinos* (median over its genes, per sample) and the geometric mean of the metatranscriptomic expression of 20 genes, for 1,000 random draws from all moderately expressed genes (between the 25th and 90th percentiles of mean expression, housekeeping genes excluded; blue) or from the 65 housekeeping genes (black). Red line: all 65 housekeeping genes. (B) Example regressions, one draw from each distribution (top) and all 65 housekeeping genes (bottom); one point per sample, grey band: 95% confidence interval. Housekeeping sets predict abundance better than random sets (median r 0.70 vs 0.65; all 65 genes 0.71), but the gap is smaller than in *P. calceolata*.

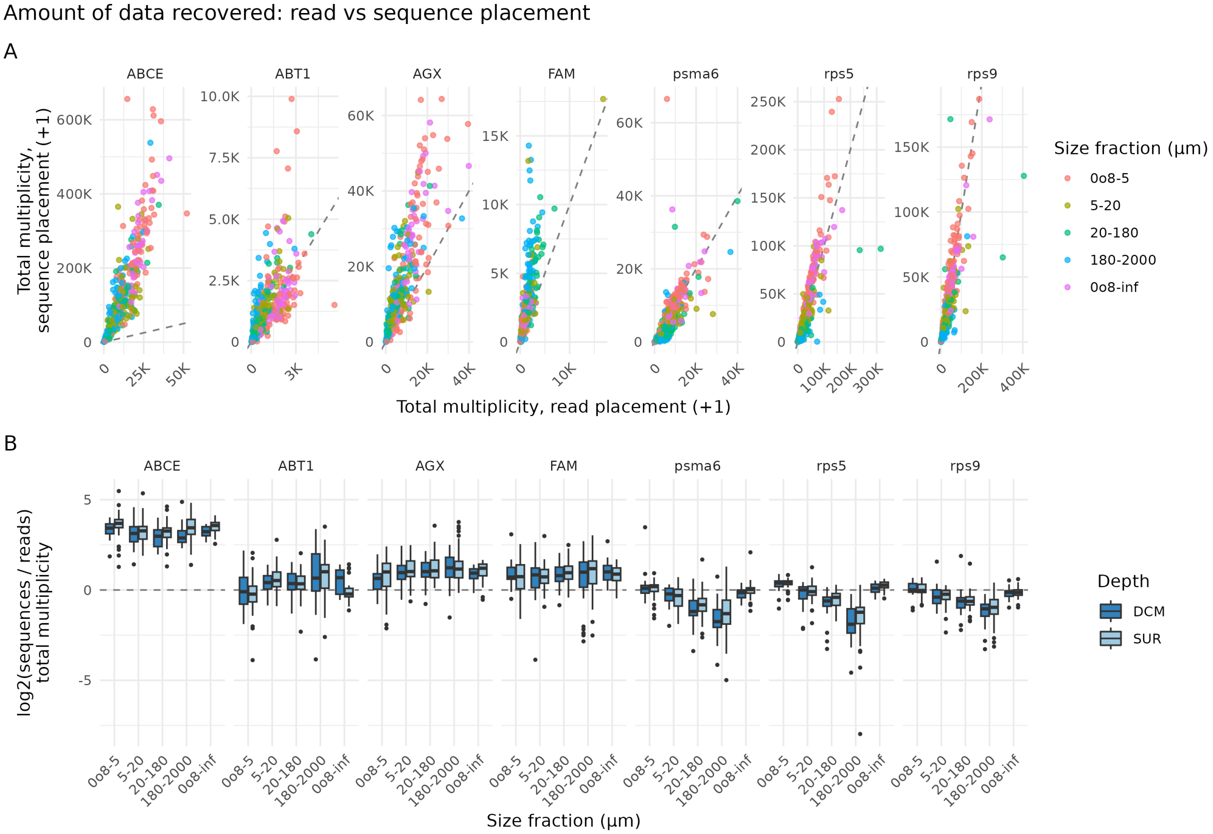


**Supplementary Figure S5.** Comparison of placing metatranscriptomic reads directly with placing MATOU assembled unigenes, for seven genes. (A) Total multiplicity per sample for each approach, by size fraction; (B) log2 ratio of sequence-based to read-based multiplicity, by size fraction and depth.

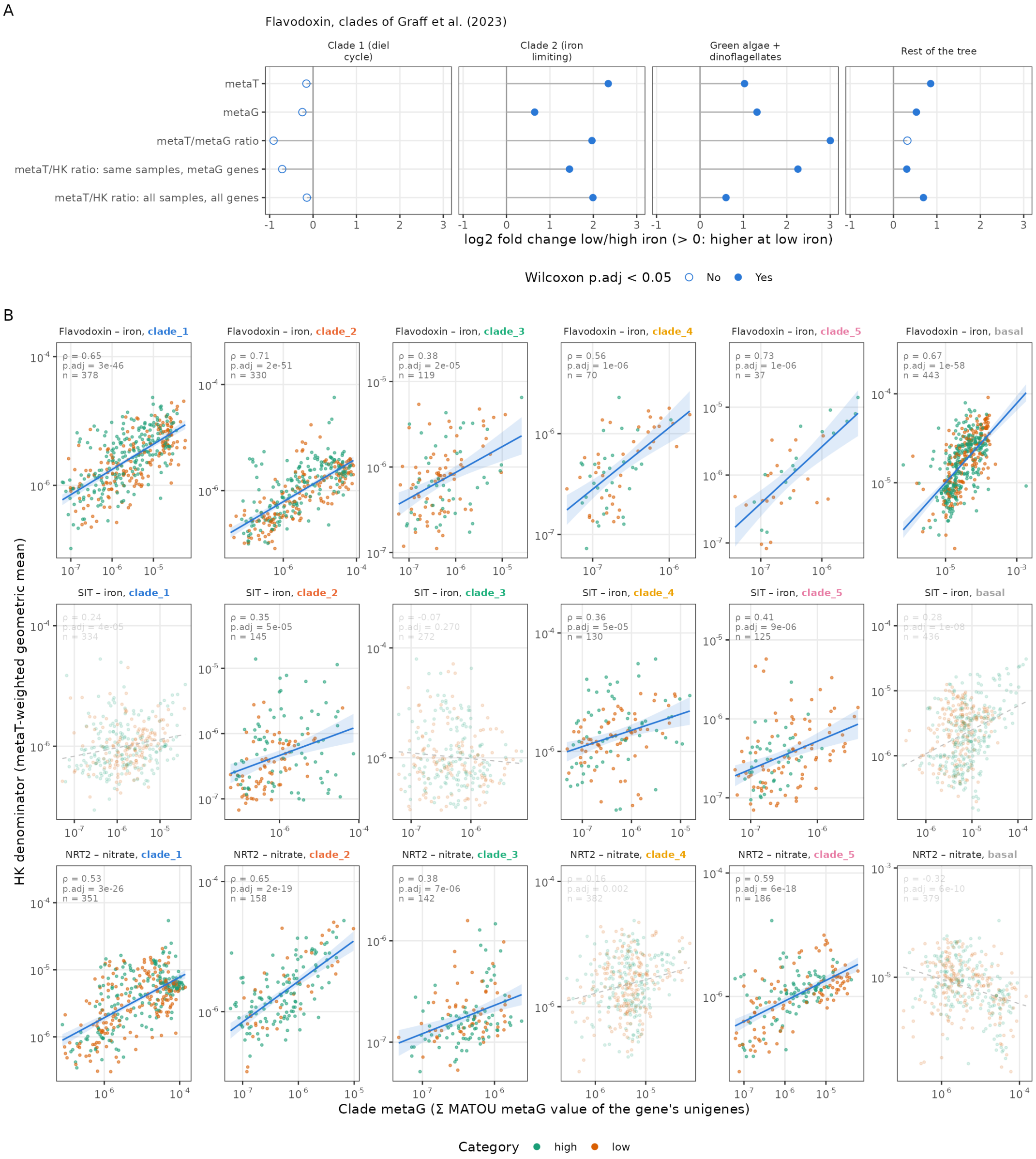


**Supplementary Figure S6.** Housekeeping-gene normalisation agrees with metagenome normalisation. (A) log2 fold change of the medians (low/high iron; > 0: higher at low iron) of each flavodoxin clade defined by Graff et al. (2023) (clade 1, diel cycle; clade 2, iron limiting; green algae + dinoflagellates; the rest of the tree), estimated from metaT, metaG, the metaT/metaG ratio and two versions of the metaT/HK ratio: one on the same samples and genes as the metaT/metaG ratio (only those with metaG) and one on all samples and genes. Filled points:

Wilcoxon p.adj $< 0.05$ (Holm-adjusted per data type). (B) HK denominator vs metaG within each clade of the metaT/HK ratio placement factorizations of Flavodoxin over iron (Fig. 2), SIT over iron (Fig. 7A) and NRT2 over nitrate (Fig. 7B); Basal: placements outside every clade. Each point is a Tara sample with a paired metaG sample (same station, depth and size fraction) and metaG signal in the clade, coloured by low/high iron (cutoff 0.5 nmol/L, Darwin model) or nitrate + nitrite (cutoff 1 $\mu$mol/L) category. y: HK denominator of the clade (the denominator of each unigene’s metaT/HK ratio is the geometric mean of the housekeeping-gene metaT of its lineage in that sample; these are averaged over the clade’s unigenes on a log scale, weighted by the unigenes’ metaT). x: summed MATOU metaG of the clade’s unigenes (unigenes without metaG count as 0). Both axes on a log scale. Labels: Spearman $\varrho$, its Holm-adjusted p-value (adjusted over the clades of each gene) and the number of samples. Line: linear fit on log axes, with 95% CI; panels with $\varrho < 0.3$ or p.adj $\geq 0.05$ are dimmed and their fit is dashed.

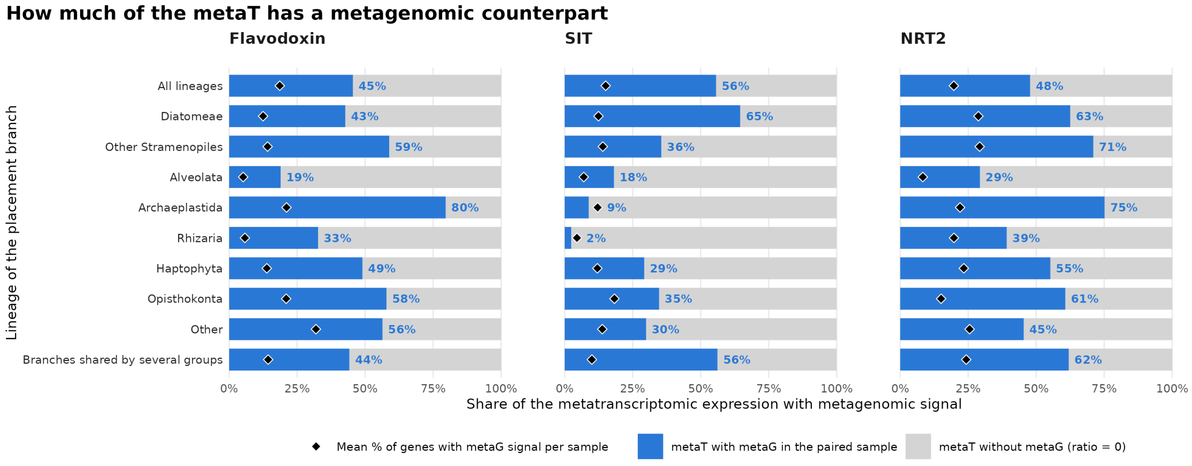


**Supplementary Figure S7.** Share of the metatranscriptomic signal of Flavodoxin, *SIT* and *NRT2* with a metagenomic counterpart, by lineage. Only metaT samples with a paired metaG sample (same station, depth and size fraction) are used: 445, 439 and 443 of the 581 metaT samples, holding 76%, 74% and 79% of the Flavodoxin, *SIT* and *NRT2* metaT. Unigenes are assigned to the lineage of the reference sequences below their best placement branch. Bars give the share of each lineage’s normalised metaT carried by unigenes with metaG reads in the paired sample (blue) or without them (grey; these get a metaT/metaG ratio of 0); numbers next to the bars give the blue share. Diamonds give, for each lineage, the mean over paired samples of the percentage of its expressed unigenes with metaG reads in the paired sample (each sample weighs the same).

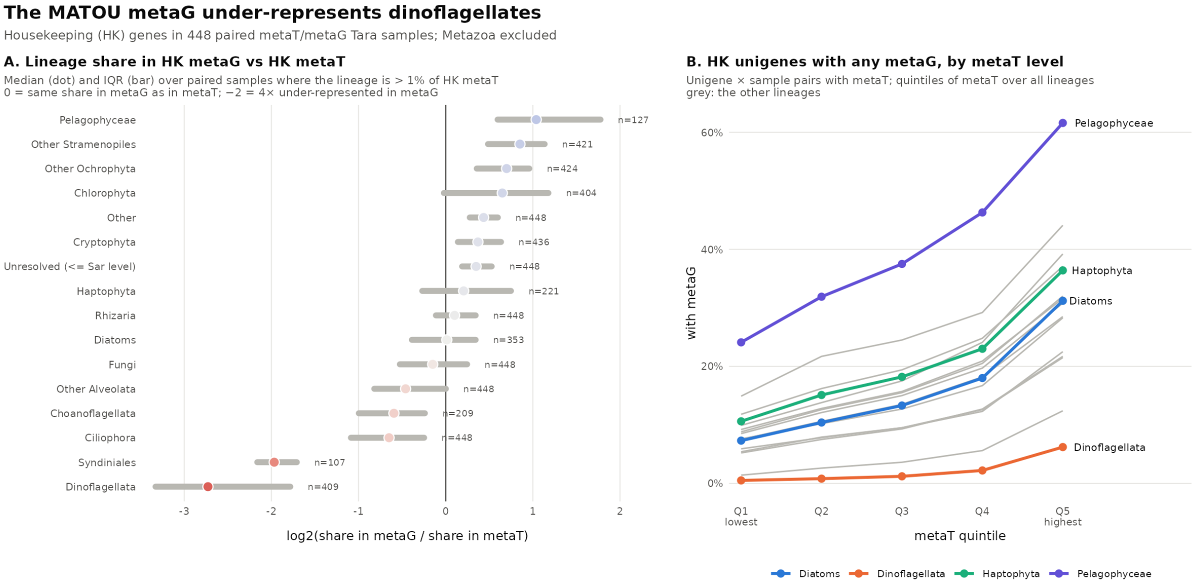


**Supplementary Figure S8.** The MATOU metagenome under-represents dinoflagellates. (A) log2 ratio between the share of each lineage among housekeeping (HK) gene metaG reads and its share among HK metaT reads (median and IQR over 448 paired Tara samples; Metazoa excluded). (B) Fraction of HK unigenes expressed in the metaT that have any metaG signal, by metaT expression quintile.

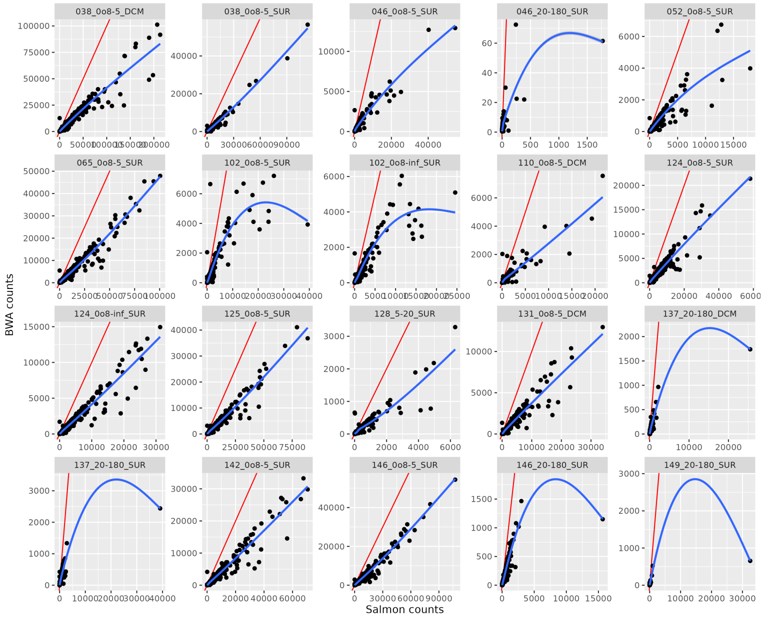


(a) *Pelagomonas calceolata*

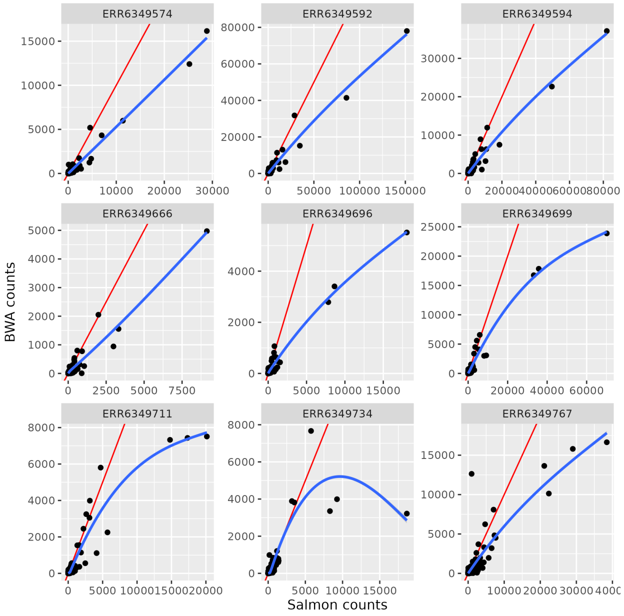


(b) *Florenciella*

**Supplementary Figure S9.** Gene counts from BWA-mem2 (filtered at ≥95% identity) vs Salmon for the transcriptomes of (a) *Pelagomonas calceolata* and (b) *Florenciella* in a subset of Tara metatranscriptomes (one panel per sample; red: 1:1 line; blue: smooth fit). Counts are strongly correlated, with BWA giving consistently lower counts than Salmon. In a few samples (mostly 20–180 $\mu$m) only a handful of genes have high Salmon counts.
