## Supplementary Table captions for "Inferring robust gene expression variation in eukaryotic metatranscriptomes"

### Supplementary Tables

#### Supplementary Table T1

**Supplementary Table T1.** Reference trees, placement quality and taxonomic composition of the 318 candidate housekeeping genes (Strassert et al. 2021) after placement of the MATOU unigenes. One row per gene. Key marine groups: Chlorophyta, diatoms, Dinoflagellata, Haptophyta and Ciliophora. “Other”: Fornicata, Metamonada and Breviatea, anaerobic lineages with long-branch references that are absent from 18S and from the whole metaT catalogue, so reads assigned to them are misplacements.

- **houseg:** gene name.
- **label:** functional category (UniProt).
- **longbranch_frac:** fraction of the placed abundance (multiplicity) on the 1% longest edges of the reference tree.
- **wmed_pend:** multiplicity-weighted median pendant length of the best placements, i.e. distance of the reads to the references.
- **top2_frac:** fraction of the placed abundance on the two edges with most abundance (4 samples).
- **min_cov:** lowest coverage among the key marine groups, where coverage is the fraction of the group’s reference species present in the gene’s reference tree.
- **worst_group:** the key marine group with that lowest coverage.
- **frac_fragment:** fraction of the reference sequences shorter than half the median length of the gene.
- **lwr_median:** median likelihood weight ratio (LWR) of the best placement over all placed unigenes.
- **median_multiplicity_per_sample:** median over samples of the summed normalised MATOU metaT abundance of the placed unigenes.
- **ntips:** number of reference sequences (tips) in the tree.
- **branch_length:** total branch length of the reference tree (substitutions per site).
- **other_frac:** mean fraction of “Other” in the gene’s taxonomic composition over all samples.
- **dist_metaT:** Hellinger distance between the gene’s mean taxonomic composition and that of the whole MATOU metaT catalogue, over all samples (0: identical, 1: no overlap).
- **dominant:** most abundant lineage in the gene’s mean composition, with its fraction in brackets.
- **reasons:** criteria the gene fails. Without asterisk, the criteria that define the core subset: LBA, long-branch attraction (longbranch_frac > 0.5 and wmed_pend > 2); taxgap, taxonomic gap (min_cov < 0.2); fragment, fragmentary references (frac_fragment > 0.15); manual, removed by inspection (erf3b: most abundance on a 99 aa reference fragment). With asterisk, flags only: lowLWR* (lwr_median < 0.6; imprecise placement, not wrong abundance) and Other>0.4* (other_frac > 0.4). Empty: no criterion failed.

*Provided as a separate file: T1_candidate_HK_genes_summary.tsv (318 rows).*

#### Supplementary Table T2

**Supplementary Table T2.** Public marine metatranscriptomic datasets to which the transcriptomes were aligned. One row per dataset: SRA/ENA accession(s), short name, type of analysis (experimental, temporal or spatial), region, scientific focus, number of samples, approximate volume of seawater filtered, filtration set-up, filter pore size ($\mu$m) and type, RNA extraction kit, library preparation, sequencing platform and original publication(s), with links.

*Provided as a separate file: T2_datasets_aligned_transcriptomes.xlsx (12 datasets).*
